# Integrated antibody proteomics and B cell receptor sequencing to trace clonal lineages across mucosal and systemic compartments

**DOI:** 10.64898/2026.11.30.770324

**Authors:** Kristin Connelly, Lauren Stewart Stafford, Luke S. Hebert, Christina A. Martins, Sean A. Knudson, Yelenna Skomorovska-Prokvolit, Michelle Moyer, Weiwei Peng, Juyeon Park, Jordan Lemus-Reyes, James A. Ferguson, Franziska M. Pflaum, James D. Allen, George Georgiou, Andrew B. Ward, Jenna J. Guthmiller, Stephanie N. Langel, Allison Seeger

**Affiliations:** Department of Biomedical Engineering, Cockrell School of Engineering, University of Texas at Austin, Austin, TX, USA; Department of Pathology, Center for Global Health and Disease, Case Western Reserve University School of Medicine, Cleveland, OH, USA; Department of Molecular Biosciences, University of Texas at Austin, Austin, TX, USA; Department of Chemical Engineering, University of Texas at Austin, Austin, TX, USA; Department of Integrative Structural and Computational Biology, The Scripps Research Institute, La Jolla, CA, USA; Department of Immunology and Microbiology, University of Colorado Anschutz Medical Campus, Aurora, Colorado, USA; Florida Research and Innovation Center, Cleveland Clinic, Port Saint Lucie, FL, USA

**Keywords:** Mucosal immunity, antibody, ferret, influenza, hemagglutinin, BCR-seq, antibody proteomics

## Abstract

Mucosal immunity is central to protection from influenza and other respiratory pathogens. Mucosal antibody responses are established molecular determinants of respiratory infection but approaches to resolve these responses across anatomical compartments at molecular resolution remain limited. We developed an integrated methodology which employs bottom-up LC-MS/MS antibody proteomics and tissue-specific B cell receptor (BCR) sequencing to quantitatively identify and trace lineages across diverse mucosal biofluids and in circulation. We used this toolkit here in a proof-of-concept study to analyze the humoral responses in ferrets, an informative animal model for influenza and other respiratory pathogens. We applied the workflow to a lactating ferret dam, sampling milk alongside nasal cavity, lower respiratory tract (bronchoalveolar lavage fluid), and blood, and to an influenza A virus-infected ferret sampled at the same respiratory and systemic sites. Additionally, we determined tissue-associated repertoire compositions across nine distinct anatomical sites. Using bottom-up LC-MS/MS analysis, we longitudinally determined clonal identities and dynamics between secreted IgG and IgA lineages in serum, lower respiratory tract samples, milk, and upper respiratory secretions. Hemagglutinin-specific serum IgG proteomics further recovered antigen-enriched antibody lineages and traced their persistence across respiratory and systemic compartments. Together, the results establish a molecular approach for deconvolving mucosal antibody responses across compartments and time, and more broadly, provide an experimental framework for investigating local humoral immunity to respiratory pathogens across host species.

**Importance:** Mucosal immunity is a major focus of infectious disease research, reshaped by the COVID-19 pandemic and influenza spillover events, which occur at mucosal surfaces and highlight the need to understand how antibodies at the sites of infection shape disease pathogenesis, protection, and transmission. However, molecular tools for linking tissue-associated B cell receptor repertoires to antibodies secreted into systemic circulation and at mucosal sites remain limited. We present integrated bottom-up LC-MS/MS antibody proteomics and BCR-seq for characterizing antibody repertoires from mucosal and systemic samples over time, including in nasal washes, saliva, blood, and milk. In parallel, we characterize BCR repertoires from seven and nine tissues in two ferrets, including mucosal samples, lymph nodes, spleen, tonsils, and blood. We demonstrate this framework in the ferret, an important model for influenza transmission and pathogenesis. The framework can be broadly adapted to studies of mucosal immunity across respiratory pathogens, host species, and longitudinal sampling designs.

## Introduction

Influenza vaccines must be seasonally updated to maintain protection due to the airborne, highly transmissible, and rapidly mutating nature of the virus^1^. Local antibody responses, particularly IgA, are known to contribute to mucosal protection at the site of virus entry and potentially prevent infection and onward transmission^2–4^. Nevertheless, influenza immunity is characterized predominantly using systemic samples, especially serum^5,6^. Hemagglutinin glycoprotein (HA) is the major surface antigen of influenza viruses and binds sialic acid receptors on host cells to initiate infection^6^. Hemagglutinin inhibition (HAI) titers are well-established correlates of protection^7,8^, but as serum-based measurements they report systemic IgG and provide little information about antibody responses at mucosal surfaces^1^. We have comparatively limited molecular resolution of the antibodies and B cell receptor (BCR) repertoires present at mucosal sites enriched for IgA responses. Addressing this gap requires an experimental model in which respiratory compartments can be sampled and interrogated at the level of individual clones.

The domestic ferret, *Mustela putorius furo*, is the gold-standard preclinical model for influenza research and well suited for molecular analysis of mucosal antibody responses^9^. In contrast to mice, ferrets are susceptible to infection by human influenza strains without the need for host adaptation, in part due to similar α2,6-linked sialic acid receptor distributions throughout the respiratory tract, which leads to human-like disease hallmarks such as high fever, sneezing, coughing, nasal discharge, and viral transmission via aerosolized droplets^10^. Dozens of influenza strains have been modeled in ferrets, and the evaluation of pathogenicity and transmissibility of novel influenza viruses in ferrets is regularly considered in risk assessment algorithms for pandemic preparedness^10,11^. Ferret size and anatomy yield sample volumes from mucosal compartments that are orders of magnitude greater than those obtainable in mice, enabling the repeated, non-terminal collection of nasal washes and bronchoalveolar lavage fluid (BAL) required for proteomic and repertoire analysis from the same animal over time. This presents an opportunity to study mucosal immunity longitudinally in anatomically distinct respiratory compartments^12^. Together, human-like disease and the accessibility and volume of mucosal samples make the ferret well suited for profiling antibody responses induced by influenza virus infection and vaccination. Because ferret V(D)J genomic architecture and BCR gene usage is similar to humans^13–16^ and ferrets recapitulate human influenza transmission^10,11,17^, the same model permits antibody and BCR repertoire measurements to be linked to transmission outcomes, with the potential to inform human mucosal biology.

Ferret-specific immunological reagents are especially scare. This limitation has prompted collaborative efforts in the field, including those supported by the Centers of Excellence for Influenza Research and Response (CEIRR) network^18^, and several reviews have compiled commercially available and cross-reactive reagents for detecting immune cell markers and immunoglobulins, though reagents to detect ferret B cells remain limited^19,20^. Given this scarcity, a sequencing- and proteomics-based workflow is particularly well suited for the characterization of ferret antibody and B cell responses to influenza.

Here, we adapted and integrated liquid chromatography tandem mass spectrometry (LC-MS/MS) bottom-up proteomics and BCR sequencing methods to resolve antibody responses across ferret mucosal and systemic compartments, allowing us to connect tissue-associated BCR lineages to their secreted antibody products. We built on prior annotation of the ferret immunoglobulin (Ig) loci and BCR repertoire datasets^21–23^, single-cell transcriptomics studies of serum and mucosal samples^12,21,24^, and established serum antibody repertoire profiling methods^25,26^. Using this framework, we profiled (1) tissue-specific BCR repertoires; (2) secreted antibody lineages identified by LC-MS/MS; (3) repertoire diversity and lineage sharing across compartments; (4) repertoire characteristics including somatic hypermutation (SHM), CDRH3 length, and IGHV gene usage; and (5) HA-specific lineages recovered from serum IgG and traced across compartments, isotypes, and time. We applied this framework to both steady-state and influenza A virus (IAV)-infected ferrets and used it to track maternally transferred lineages from a lactating dam to her suckling kit. Additionally, we provide proteomic-level evidence for two IgG subclasses in the ferret, previously inferred from transcript data^23^, and relative quantification of circulating dimeric and monomeric IgA. Together, these analyses provide direct molecular and clonal evidence for how mucosal tissues and systemic circulation are interconnected at steady-state and during influenza virus infection. Importantly, these analyses establish a workflow for connecting BCR repertoires to secreted antibody responses across anatomically distinct compartments in an important influenza model, that is extensible to other host species and respiratory pathogens.

## Results

### Mucosal and lymphoid tissues harbor distinct BCR repertoires

The ferret model is well suited for characterizing BCR repertoires across anatomically distinct respiratory compartments, which can be sampled non-terminally and at necropsy to provide sufficient cellular material for BCR amplification (**Fig. S1**). We compared BCR lineages across respiratory and systemic compartments from two ferrets: a male ferret intranasally infected with H1N1 (A/Netherlands/602/2009), with tissues harvested at 28 days post-infection (DPI); and a healthy lactating dam previously primed and boosted intramuscularly with Afluria, a licensed inactivated quadrivalent seasonal influenza vaccine, with tissues harvested at 12 weeks post-boost (**Fig. S1**). Hereafter these ferrets are referred to as “infected” and “steady-state,” respectively.

BCR transcripts were amplified from mucosal and systemic tissues, including nasal cells, oral cells, nasal turbinates (NT), tonsils, lung, paratracheal lymph nodes (LN), intestine, spleen, peripheral blood mononuclear cells (PBMC), and BAL (**Fig. S1, Table S1**). We ran the resulting sequencing data through our filtering, annotation, and clustering analysis pipeline (https://github.com/LukeHebert/bcrseq_igseq). To account for differences in B cell sampling across tissues, we used rarefaction curve thresholding as described previously^27^, requiring a minimum clonal size of three unique sequences across tissues, removing singlet and doublet lineages (**Fig. S2,** https://github.com/krisconnell/Ferret-Mucosal-Methods). All subsequent BCR analyses used this minimum lineage threshold of three.

IGHV and IGHJ gene usage was consistent between the two ferrets and across all tissues, with a slight bias toward IGHV3 family and IGHJ4 genes (**Fig. 1A**), as seen previously by us and others^21–23^. In both ferrets, systemic and lymphoid compartments, including LN, spleen, PBMC, and tonsils, contained a greater number of lineages, whereas respiratory mucosal tissues, such as BAL and NT cells, exhibited lower lineage richness (**Fig. 1B**). Single-tissue clones, defined as lineages detected in only one tissue, dominated both repertoires: over 80% of lineages detected in the steady-state ferret and 70% of lineages in the infected ferret (**Fig. S3**). More global lineages, defined as those detected in all sampled tissues, were observed in the IAV-infected ferret (0.25% of total lineages) than in the steady-state ferret (0.01%). Additionally, lineage overlap, especially across mucosal sites, increased in the IAV-infected ferret (**Fig. 1C, Fig. S3A-C**). Although single-tissue clones dominated overall, this was not the case within the respiratory tract: in the IAV-infected ferret, fewer than 25% of lineages identified in the nasal wash, NT, BAL, and lung samples were restricted to a single tissue (**Table S1**), consistent with extensive repertoire overlap across respiratory sites.

**Figure 1.**
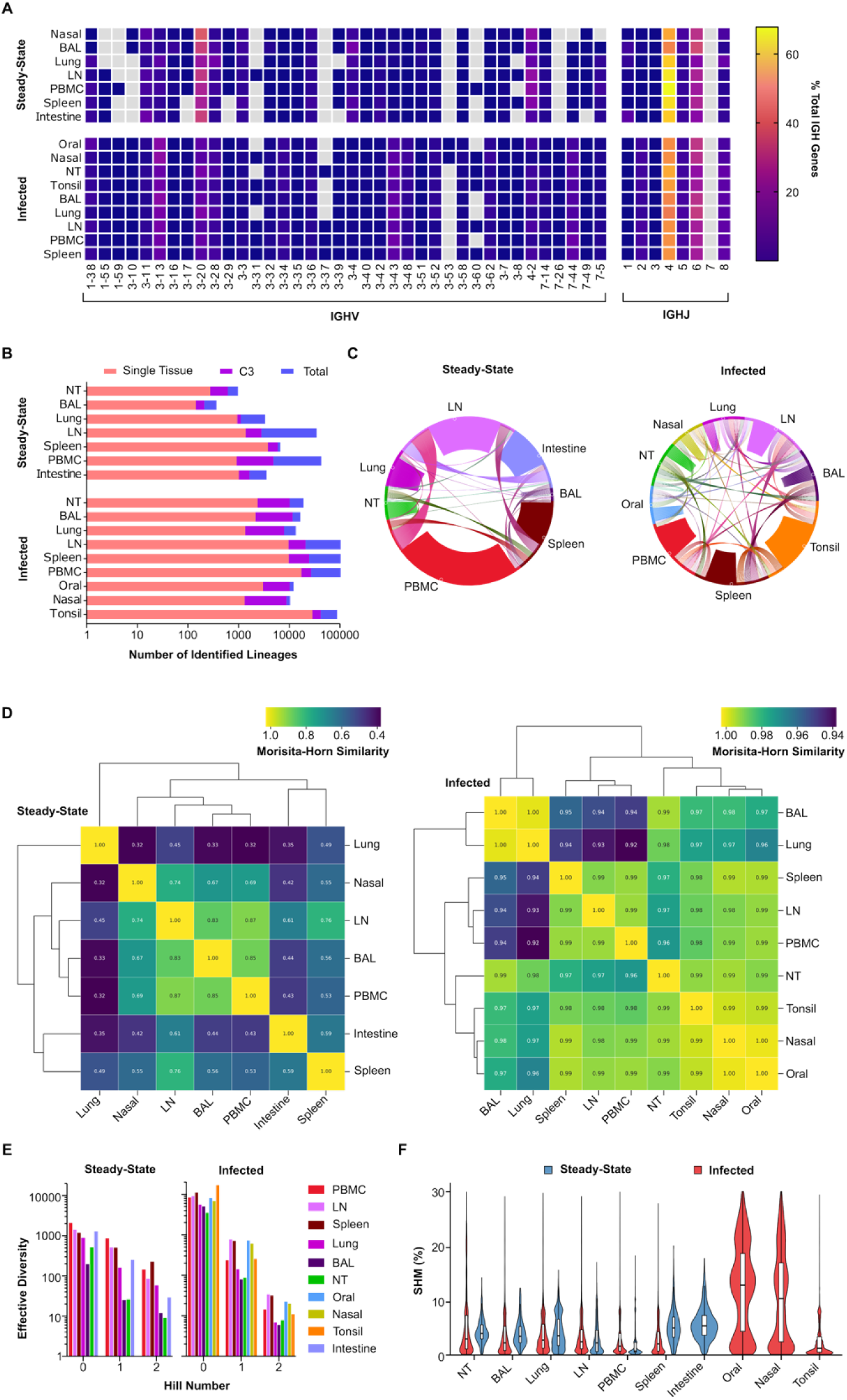
Transcriptional mucosal repertoires exhibit tissue-specific characteristics. B cell receptor lineage features for the steady-state and infected ferret. (**A**) Heat map shows IGHV and IGHJ gene expression patterns across tissue sources. The color indicates prevalence of each gene expressed, read number per gene divided by total reads per tissue. (**B**) Total BCR lineages in each tissue, number of lineages following thresholding (C3), and lineages identified in only that single tissue (single-tissue lineages). (**C**) BCR lineage sharing between tissues. Chords connect shared lineages as described in the Methods. Chord diagrams assembled using HoloView Python package. (**D**) Morisita-Horn similarity matrices showing pairwise similarity between ferret lineages. Hierarchical clustering of lineages is shown above and to the left of each matrix, colors indicate Morisita-Horn similarity index and are scaled separately for each ferret to improve visual contrast. (**E**) Effective diversity across tissues, expressed as Hill numbers of order q = 0 (observed lineage richness), q = 1 (Shannon diversity), and q = 2 (inverse Simpson diversity) following lineage thresholding. (**F**) Somatic hypermutation (SHM) of VH transcripts relative to germline IGHV gene sequences, calculated separately for each tissue.

To determine whether lineage sharing reflects broader similarity in repertoire composition across tissues, we compared pairwise repertoire similarity in both ferrets using the Morisita-Horn index. In the IAV-infected ferret, upper respiratory tract (URT), lower respiratory tract (LRT), and systemic tissues clustered together. In the steady-state ferret, the most apparent clustering was instead between cells from BAL, LN, and blood, and between intestine and spleen, with lung separated from other tissues (**Fig. 1D**). Notably, the high similarity values in the infected ferret suggest that a small number of expanded lineages are shared across sampling sites. Morisita-Horn similarity is strongly influenced by abundant lineages and captures the extent of repertoire overlap between tissues^28^. Lineage diversity provides a complementary measure of repertoire complexity within each tissue. Indeed, greater lineage richness was observed across tissues in the IAV-infected ferret, with several thousand more lineages recovered compared to the steady-state ferret (**Fig. 1E**). This difference was not reflected in Shannon or Simpson diversity, which was similar between the two ferrets across tissues. Shannon diversity was lowest in BAL and NT, intermediate in lung, tonsil, and intestine, and highest in PBMC, LN, and spleen. In the IAV-infected ferret, oral and nasal wash cell repertoires showed notably high Shannon diversity, approaching that of LN and spleen. Many tissues were dominated by a few highly expanded lineages, a pattern exceptionally pronounced in the infected ferret (**Fig. S3D**). Together, these findings suggest that repertoire composition and diversity vary across anatomical compartments, with mucosal sites exhibiting patterns that are distinct from systemic compartments as seen in other human and mouse studies^29,30^, and that these patterns differ between the two animals.

To further resolve the maturation of B cell responses across sites, we assessed SHM across mucosal and systemic compartments. SHM levels were similar between the two ferrets in matching tissues (**Fig. 1F**). SHM was lowest in PBMC and LN, intermediate in NT, BAL, lung, intestine, and spleen, and highest in the nasal and oral cell samples of the IAV-infected ferret (10-12%). Together with the high lineage overlap between these two sites (49.9%, **Fig. S3A**), this is consistent with local stimulation and affinity maturation following intranasal infection. Tonsil SHM was comparable to that in LN, PBMC, and spleen. Stratifying SHM by isotype revealed the high SHM in URT samples was driven by highly mutated IgA, and IgA was consistently the most mutated isotype across all tissues in the infected ferret, followed by IgG and then IgM (**Fig. S3E**).

### Secreted IgG and IgA lineages are recoverable from low-volume mucosal secretions

To our knowledge, this is the first molecular characterization of secreted IgG and IgA across serum and mucosal compartments in ferrets. We combined bottom-up LC-MS/MS of secreted IgG and IgA with donor-matched tissue BCR-seq databases to directly identify antibody lineages in mucosal secretions and serum. Secreted antibody lineages were identified by mapping CDRH3 peptides to the corresponding donor-matched BCR databases, as established in humans^25^. Protease selection is critical for generating CDRH3-overlapping peptides of suitable length and physicochemical properties for efficient ionization, detection, and confident identification by LC-MS/MS. We tested several proteases for the digestion of ferret IgG and IgA both *in silico* and *in vitro*, including a combination of trypsin and ProAlanase for the steady-state ferret and Alpha-lytic protease for the infected ferret (**Fig. S4**). We analyzed purified Ig from serum, BAL, URT secretions (pooled oral and nasal washes), and milk, as available for each ferret, then mapped CDRH3 peptides identified by LC-MS/MS to the donor-matched BCR databases. Despite limited volumes and antibody concentrations, lineages were detected in every biofluid sampled. The number of identified lineages ranged from 7 (URT IgA) to 165 (serum IgG) across isotypes, tissues, and timepoints (**Table S2**). The workflow enabled recovery of secreted antibody lineages even from low-volume, non-terminally collected respiratory samples, supporting longitudinal characterization of mucosal antibody responses during infection.

### Antibody lineages can be traced across biofluids and following passive antibody transfer

In the steady-state dam, lineage overlap was greatest between milk and serum IgA (76.7%), followed by the milk and serum IgG (70.2%). No lineages were shared between milk IgG and milk IgA (**Fig. 2A-B**), suggesting that the two isotypes in milk may derive from distinct B cell populations. Despite low recovery of secretory IgA, we identified IgA lineages in URT secretions of the steady-state dam (**Fig. 2A**), including lineages also detected in milk IgA and, to a lesser extent, in serum IgG and serum IgA (yellow box, **Fig. 2B**). Additionally, we traced antibody lineages from the steady-state dam to her suckling kit serum IgG (**Fig. 2A**). We identified 62 lineages in kit serum IgG that mapped to the maternal BCR database, demonstrating that the workflow can resolve passively transferred antibodies at the lineage level. The steady-state dam’s comprehensive donor-matched BCR database also revealed that many soluble antibody proteins identified mapped to lineages detected in only a single tissue (as indicated by the green boxes in the plots below the repertoire heat maps, **Fig. 2A**).

**Figure 2.**
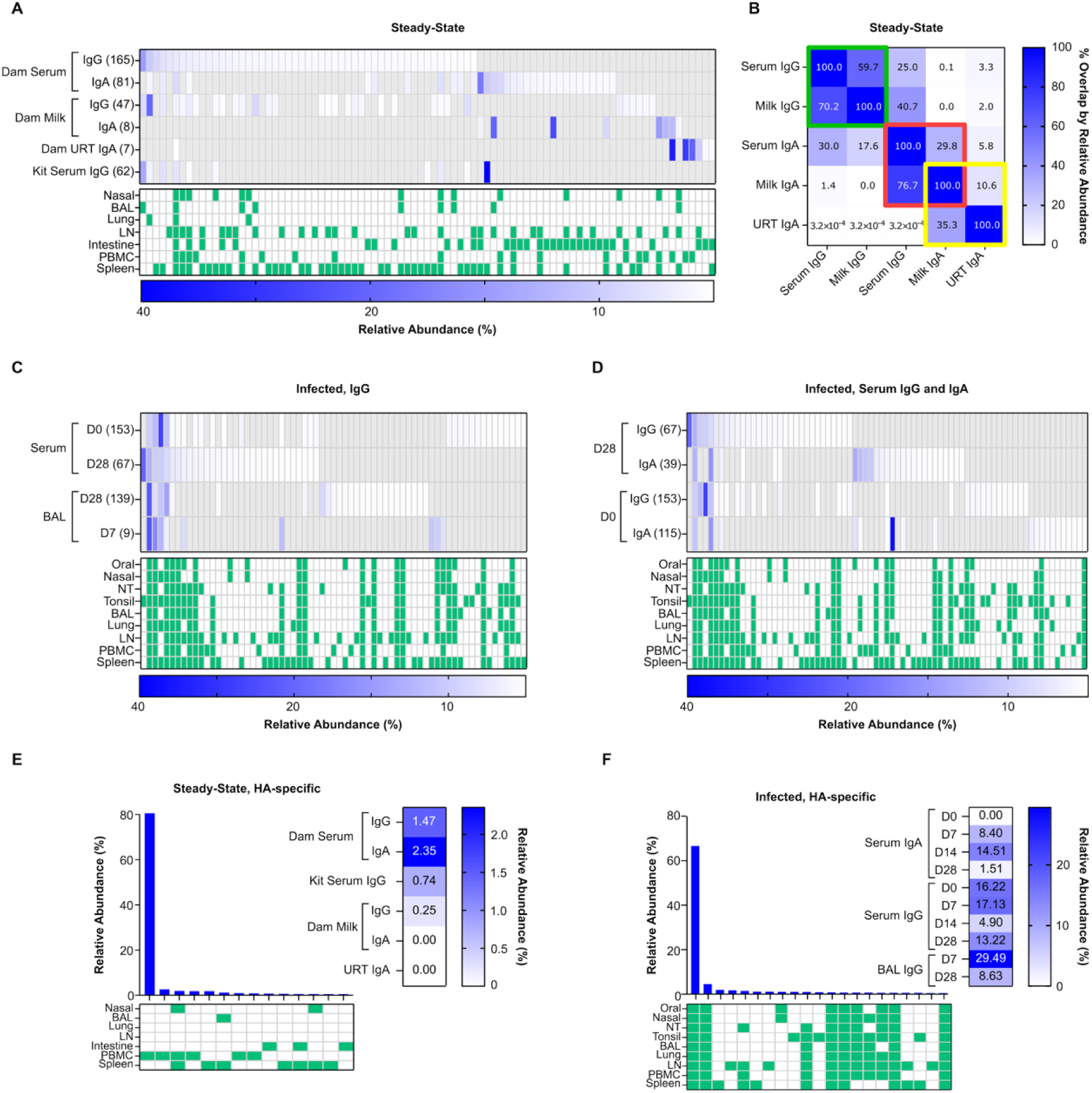
LC-MS/MS can resolve IgG and IgA proteomic lineages in mucosal compartments. The heatmaps in (**A, C-F**) show the relative abundance (> 0.5%) of proteomic antibody lineages (top) and the identification of a corresponding B cell receptor lineage is shown below (green boxes, bottom). The total number of proteomic lineages identified is indicated by the parenthetical number in the legend. The color bars show relative abundance of each proteomic lineage detected by LC-MS/MS (lineage XIC divided by total XIC). (**A**) Circulating IgG and IgA repertoires in the steady-state ferret dam serum, milk, URT secretions (pooled nasal wash and oral swab samples), and paired kit serum. (**B**) Proportions of shared lineages (summed lineage abundances of the leftmost repertoire based on lineage presence in the bottom repertoire, conserving directionality) across serum and mucosal IgG and IgA repertoires in the steady-state ferret. Green, red, and yellow boxes highlight lineage overlap across serum/milk IgG, serum/milk IgA, and milk/URT IgA, respectively. (**C**) Serum and BAL IgG repertoires in the infected ferret over time. (**D**) Relative abundance of circulating IgG and IgA repertoires over time in the infected ferret. In (**E-F**), relative abundance of HA-specific serum IgG lineages is plotted as bars (top) in the steady-state ferret dam (**E**) and infected ferret (**F**). The percentage of the serum, milk, and URT proteomic repertoires that correspond to HA-specific serum IgG repertoires in the steady-state dam are displayed in the heat map (right, **E**). The percentage of the serum IgA and BAL IgG repertoires that correspond to HA-specific serum IgG repertoires in the infected ferret are displayed in the heat map (right, **F**).

The IAV-infected ferret underwent sequential sampling of serum and BAL to track the changing antibody repertoire, especially in the LRT, as influenza infection progressed. Non-terminal BAL and blood were collected at 0, 7, 14, and 28 DPI (**Fig. S1**). Total IgG and IgA repertoires overlapped substantially across all four timepoints (19-63%, **Fig. 2C-D**, **Fig. S5**). The most abundant BAL IgG lineages at 7 and 28 DPI were also identified in the serum, and the few lineages unique to the BAL were detected at lower abundances (**Fig. 2C**). BAL and serum IgG overlap exceeded 75% at 7 DPI and declined to approximately 60% by 28 DPI (**Fig. S5**). In contrast to the steady-state ferret, the infected ferret showed many highly abundant lineages mapping to BCRs from multiple tissues across both the IgG and IgA repertoires (**Fig. 2D**).

### HA-specific antibody lineages can be traced across respiratory compartments and the course of infection

To demonstrate that LC-MS/MS proteomics can resolve antigen-specific antibody responses, we purified HA-specific IgG from the serum using a recombinant HA protein matched to each ferret’s exposure history and traced the corresponding antibody lineages across mucosal compartments. Serum IgA recovery was insufficient for HA-pulldowns, so HA-specific IgA lineages were inferred by clonal relationship to HA-specific IgG lineages rather than measured directly. The HA-specific IgG repertoires in both ferrets were highly polarized (**Fig. 2E-F**), with a single lineage accounting for 66.6 and 80.1% of the repertoire, respectively. HA-specific lineages purified from serum IgG were also detected in mucosal compartments, at much lower levels in the steady-state ferret (**Fig. 2E**) than in the infected ferret (**Fig. 2F**). In the steady-state ferret these lineages mapped almost entirely to a single tissue BCR source (**Fig. 2E**), whereas in the infected ferret they mapped to many tissue sources (**Fig. 2F**).

### Two ferret IgG subclasses are detectable at the protein level

To further resolve the contributions of circulating and mucosal antibody, we used LC-MS/MS and mass photometry to assess the ratios of IgG subclasses and polymeric IgA in the biofluids collected. Two IgG subclasses have been detected at the transcript level by us and others in ferrets^16,18^, but to our knowledge this is the first proteomic confirmation, and they are not annotated in the ferret proteome (UniProt accession UP000000715). These subclasses will be referred to here as IgG2 and IgG4 to maintain consistency with IMGT and Walsh and Yang et al.^21^, though we have shown previously that they share no homology with human IgG2 and IgG4, and that clear homologs are absent in human, mouse, and dog^23^ (**Table S3**). IMGT currently annotates IGHG2 as a pseudogene, but we and others have shown transcriptional evidence of a functional IGHG2 transcript^21,23^, and the peptide recovery reported here provides protein-level confirmation.

Ferret IgG2 and IgG4 have identical CH1 and CH3 amino acid sequences but differ in the hinge and CH2 regions, which share 83% homology. To determine the relative abundance of each subclass, we quantified only informative peptides covering the hinge and CH2 regions (**Fig. 3A**). In both Alpha-lytic protease- and trypsin-digested IgG samples, IgG2 and IgG4 CH2-specific peptides were recovered from every tested sample (serum, BAL, and milk IgG from both ferrets as applicable), spanning 93% of the IgG2 and 90% of the IgG4 CH2 regions with 52 unique IgG2-specific peptides and 17 unique IgG4-specific peptides recovered (6,138 and 498 PSMs, respectively). Relative abundance (percent of total IgG XIC) was greater for IgG2 than IgG4 in both ferrets and across all timepoints, with 8 to 20% of IgG peptides mapping solely to IgG2 and 0.5 to 2% mapping solely to IgG4 (**Fig. 3B**). Superposition of ferret IgG2 and IgG4 constant regions onto human IgG1 confirmed that the CH2 regions of ferret IgG2 and IgG4 vary considerably from the human CH2 (**Fig. 3C**) and that sequence alignment scores and RMSD values following alignment recapitulate the low similarities seen at the sequence level (**Table S4**).

**Figure 3.**
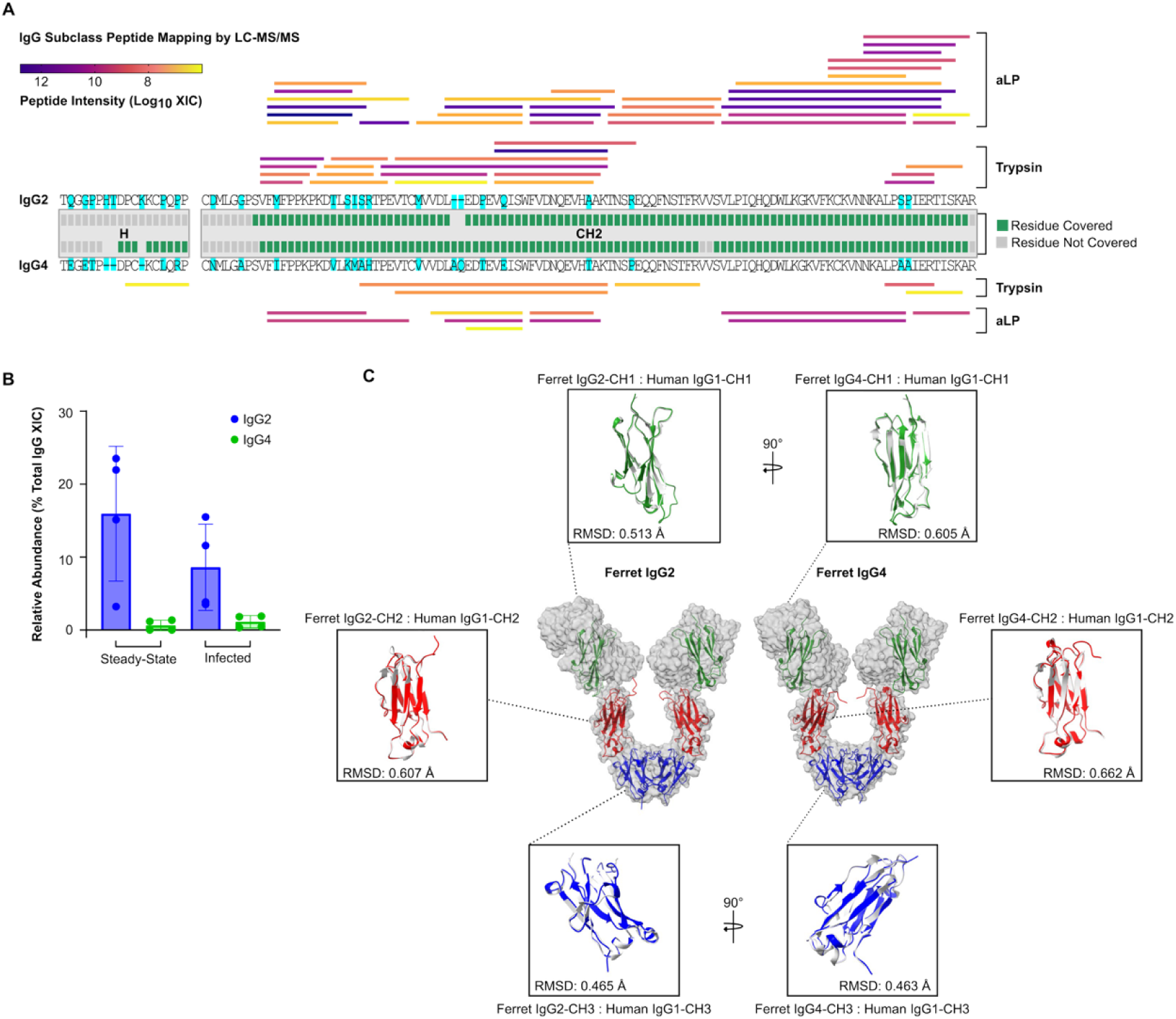
LC-MS/MS identification and relative quantification of ferret IgG2 and IgG4. (**A**) All IgG purifications from the steady-state and infected ferret (plasma, milk, and BAL) were analyzed for subclass distribution. Subclass-discriminating IgG peptides identified by LC-MS/MS were mapped to the hinge (H) and CH2 regions of ferret IgG2 and IgG4. Each horizontal bar represents one peptide, and bar color encodes extracted ion chromatogram (XIC) intensity on a log scale. Peptides from the infected ferret were generated by Alpha-lytic protease (aLP) digestion, and peptides from the steady-state ferret were generated by trypsin digestion. Ferret IgG2 and IgG4 H and CH2 amino acid sequences obtained as described in the Methods. (**B**) IgG2- and IgG4-specific peptides quantified relative to total IgG: XIC values of subclass-specific peptides were normalized to total IgG XIC within each sample. Bars show mean ± SD of 8 independent digestions. All peptides mapped in panel A are included. (**C**) Comparison of the ferret IgG2 and IgG4 heavy chain structures predicted by AlphaFold 3.0. Structural models of CH1 (green), CH2 (red), and CH3 (blue) from ferret were aligned to human IgG1 (surface diagram, light gray). The side panels show the superimposition of each chain from ferret IgG2 and IgG4 to the human IgG1 heavy chain. The models of human IgG1 were used from Protein Data Bank (PDB) 5JII (Fc domains) 7FAB (Fab domains).

We additionally determined the ratios of monomeric and dimeric IgA (mIgA, dIgA) in the serum of the steady-state ferret by mass photometry and confirmed the presence of J chain and secretory component peptides in our LC-MS/MS analyses (**Fig. 4A-B**). Serum IgA was predominantly dimeric, consistent with reports in many non-hominoid mammals^31^ and in contrast to human serum IgA, which is 80 to 90% monomeric^32^. J chain was co-purified with IgA from both serum and milk, providing independent proteomic confirmation of polymeric assembly in both compartments (**Fig. 4B**).

**Figure 4.**
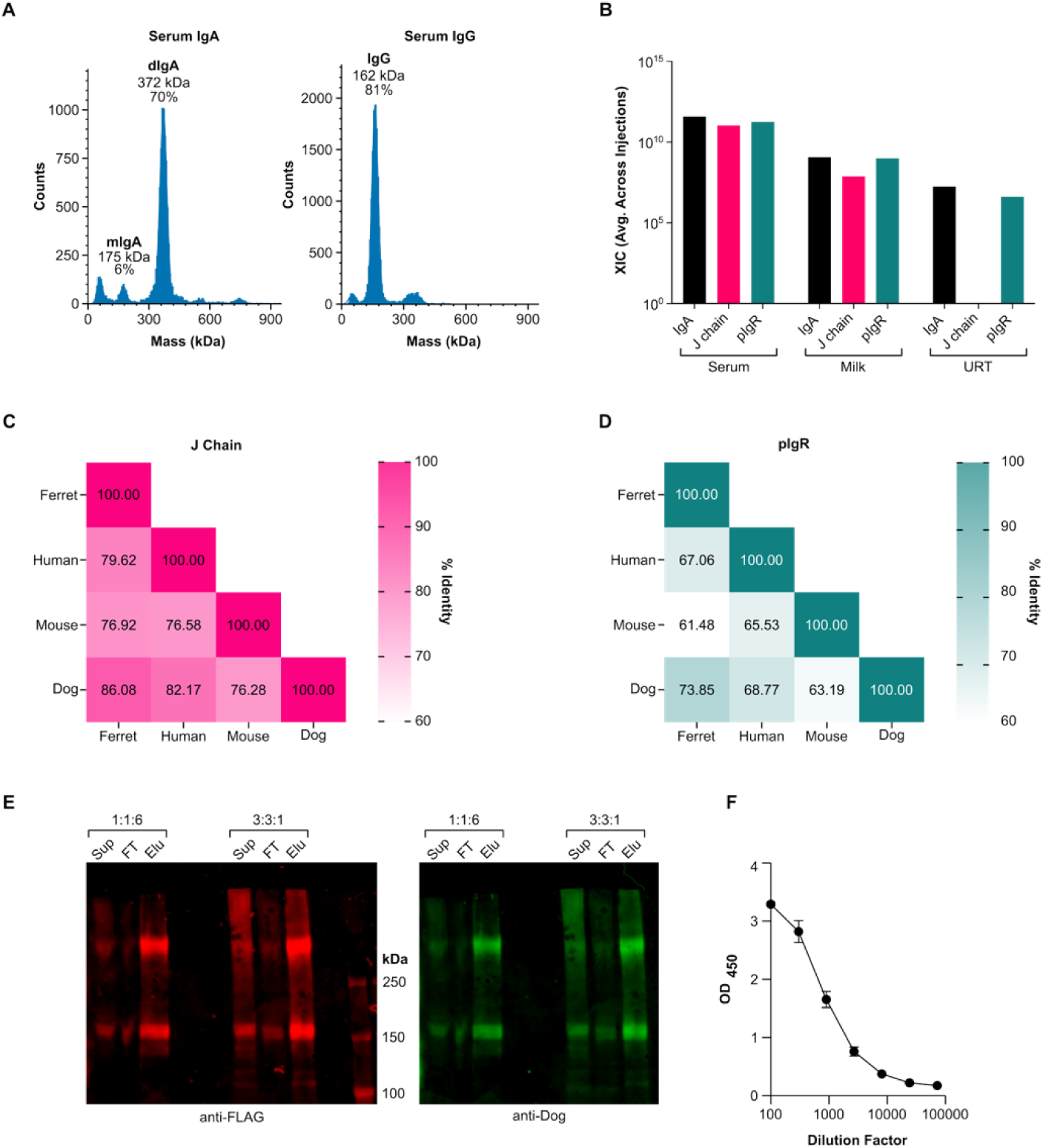
Characterization of ferret polymeric IgA, J chain, and secretory component and expression of a ferretized dimeric IgA antibody. (**A**) Mass photometry of affinity-purified serum IgA (left) compared to IgG (right) from the steady-state ferret. Mass distributions are shown as histograms with the y-axis representing counts; peaks corresponding to IgG (∼162 kDa), monomeric IgA (∼175 kDa), and dimeric IgA (∼372 kDa, two monomers + J chain) are marked. (**B**) Extracted ion chromatogram (XIC) intensities of secretory component- and J chain-derived peptides in steady-state ferret serum, milk, and upper respiratory tract (URT; pooled nasal wash and oral swab) samples. Values are the mean of three injections per sample. Because values are not normalized, intensities are comparable only within a sample type and indicate detection rather than relative abundance across compartments. (**C** and **D**) Percent identity matrices for alignments of full-length ferret J chain (**C**) and polymeric immunoglobulin receptor (pIgR) (**D**) amino acid sequences (accession XP_004766376.1 and XP_004756245.1, respectively) with homologs from human, mouse, and dog (J chain accessions P01591, P01592, A0A8I3RW25; pIgR accessions P01833, O70570, A0A8I3MFY4). Full sequence alignments are available in **Fig. S6**, with the secretory component annotated in pIgR. (**E**) Recombinant ferretized dimeric IgA. Was expressed in Expi293F cells transfected with ferret IgA heavy chain, lambda light chain and J chain plasmids at heavy:light:J ratios of 1:1:6 or 3:3:1, and FLAG-tagged IgA was purified from culture supernatant by anti-DYKDDDDK affinity chromatography. Cleared supernatant (Sup), column flow through (FT) and eluate (Elu) were separated under non-reducing conditions on 3 to 8% Tris-Acetate gels. Total protein, visualized by Western blot, parallel membranes probed with mouse anti-FLAG (left, red) or goat anti-dog IgA (right, green). Showing separate membranes run in parallel from the same samples. Molecular weight standards are indicated at right of the anti-FLAG membrane, but are the same for both membranes. (**F**) ELISA of ferretized CR9114 IgA binding to A/California/07/2009 rHA.

The ferret J chain and polymeric immunoglobulin receptor (pIgR) sequences used as references to search LC-MS/MS spectra were derived from NCBI Gnomon predictions (XP_004766376.1 and XP_004756245.1, respectively), because to our knowledge no curated ferret J chain or pIgR sequences are available. Both are more similar to dog (86% and 74% identity) than to mouse or human (**Fig. 4C-D, S6**).

To validate our IgA findings in ferret, we expressed the pan-influenza binding CR9114^33^ monoclonal antibody variable region in a dimeric ferretized IgA format and characterized its binding towards HA via ELISA (**Fig. 4E-F**). Because J chain is required for IgA dimerization, we tested two plasmid ratios to determine which gave better yield of dimeric IgA, one weighted toward J chain (heavy:light:J of 1:1:6) and one weighted toward heavy and light chain (3:3:1). Under non-reducing conditions, eluates from both expressions contained two major species migrating at approximately 150 kDa and above 250 kDa, consistent with monomeric and dimeric IgA, respectively (**Fig. 4E**). Recombinant production of multimeric IgA characteristically yields a mixture of both species, and size exclusion chromatography is required to resolve pure dimeric IgA^34^. Both species were detected on parallel membranes probed with anti-FLAG, which recognizes the tagged heavy chain, and with anti-dog IgA, which cross-reacts with ferret IgA, confirming that each contains both the heavy chain and an intact IgA constant region. The 3:3:1 ratio yielded modestly more total recovered IgA than 1:1:6, with a similar distribution of monomeric and dimeric species. Purified IgA bound recombinant A/California/07/2009 (H1N1) hemagglutinin in a dose dependent manner by ELISA (**Fig. 4F**), confirming that the ferretized construct retains HA specificity.

## Discussion

Here we establish a proof-of-concept BCR and antibody map of ferret respiratory mucosal humoral immune responses, integrating tissue-associated BCR repertoires and secreted antibody profiles across anatomically distinct compartments and sampling timepoints. We leverage comprehensive tissue-specific BCR data to deconvolve the proteomic compositions of mucosal biofluids for an H1N1-infected and a steady-state, vaccinated, previously lactating ferret. Together, these animals show that the approach is feasible across distinct host states. They also illustrate the breadth of tissues that can be sampled in the ferret, spanning the URT, LRT, gastrointestinal, and systemic compartments.

Integration of BCR sequencing with LC-MS/MS antibody repertoire profiling further enables molecular characterization of secreted antibodies in mucosal biofluids. Our demonstration of maternal-to-offspring lineage tracing extends the approach to studies of passive antibody transfer and maternal antibody interference, especially relevant given recent advances in the maternal-neonatal ferret model^35,36^, and applicable to passive antibody transfer in other species. More broadly, this workflow enables precise characterization of the compartmentalization and evolution of mucosal antibody responses, as well as longitudinal investigation of antibody recall and immune imprinting following sequential infection or vaccination, a challenge in influenza research and one the ferret is particularly well suited to address^37–40^. Linking secreted antibodies to their corresponding BCR lineages may also facilitate identification and recovery of naturally occurring mucosal antibodies for functional characterization. While developed here using influenza in ferrets, this approach is broadly adaptable to other respiratory pathogens, animal models, and mucosal samples.

While our method is applicable to a variety of host species, our analyses also revealed ferret-specific antibody characteristics, namely the presence of two IgG subclasses at the protein level and the proportions of polymeric IgA in circulation. The existence of two distinct IgG subclasses in ferrets was recognized only recently, from genomic and BCR sequence analysis^21,23^. We confirmed both subclasses in circulation, with substantially more IgG2 than IgG4 (**Fig. 3A-B**), mapping and quantifying subclass-specific peptides using translated IgG2 and IgG4 sequences from our previous BCR data^23^. We have included these sequences to support future ferret and ferretized monoclonal antibody expression (**File S1**).

Fully ferret monoclonal antibodies, especially against influenza, will be informative for translating ferret repertoire responses to human in preclinical studies and for elucidating antibody effector functions in the ferret. Ferret Fcγ receptors have recently been characterized, but binding was measured only against ferret IgG4, the sole subclass known at the time^41^. Effector function data for ferret IgG2, the more abundant subclass in circulation, are therefore still lacking.

Unlike humans, where mIgA is four to five times more abundant than dIgA in circulation^31,32^, ferret serum contains substantially more dIgA than mIgA. This resembles other animal models including mice, rabbits, and non-human primates^42–45^. Consistent with polymeric assembly, we detected J chain and pIgR in our IgA purifications (**Fig. 4**), using NCBI Gnomon predicted protein sequences to search our LC-MS/MS peptides. We subsequently expressed ferretized dIgA and provide the sequences here for future studies (**File S1**). These tools allow for the first molecular-level characterization of mucosal IgA responses in the ferret.

Mucosal immunity plays an important role in protection against influenza, and nasal IgA has been proposed as a correlate of protection for decades^2–4^. Many mucosal samples are minimally invasive to collect, including nasal washes, saliva, and milk. Nonetheless, our understanding of protective influenza immunity continues to rely heavily on systemic measures such as serum HAI titers^8,46,47^, in part because tools available for molecular-level analyses of mucosal samples remain limited, especially in ferrets. Our approach addresses this gap by combining the experimental accessibility of the ferret model with high-throughput profiling of both tissue-associated BCR repertoires and secreted antibodies. Compared with mice, ferrets more closely recapitulate features of human influenza infection and are large enough to yield sample volumes sufficient for proteomic analysis from repeated sampling, while remaining more experimentally tractable than nonhuman primates^48^. The ability to longitudinally sample respiratory secretions and identify antigen-specific antibodies by proteomics may be particularly valuable for studies of respiratory disease pathogenesis, transmission, vaccine efficacy, and the relationship between local and systemic immunity.

### Limitations

Although highly polarized antibody responses to influenza have been described^49^, the near-monoclonal HA-specific responses observed in both ferrets in this study warrant further investigation to determine whether this degree of focusing is a general feature of the ferret response or reflects these individual animals or exposure histories. Definitive assignment of HA specificity will also require expression and functional characterization of the corresponding recombinant monoclonal antibodies. Also, our lineage size thresholding may affect repertoire comparisons across tissues, and future studies should consider UMI barcoding. Proteomic analysis of HA-targeting antibodies was limited to serum IgG, as mucosal fluids did not yield sufficient antibody for HA affinity chromatography. Therefore, our HA-specific proteomic analysis is not a comprehensive measure of mucosal HA-specific responses. Importantly, here we do not present paired heavy and light chain sequences, required for downstream recombinant antibody expression and characterization. These sequences could be obtained using scRNA-seq with BCR enrichment, which would require custom-designed BCR probes for ferret. Finally, this study includes one animal per condition, so differences between the infected and vaccinated ferrets cannot be attributed to infection status alone.

Here we describe a workflow that links tissue-associated BCR repertoires to the antibodies secreted at mucosal surfaces and in circulation, applied across nine anatomical sites, four isotype and compartment combinations, and multiple timepoints in two ferrets. The approach recovers antibody lineages from samples as small as a nasal wash, traces individual lineages from a dam into her kit, and resolves two IgG subclasses and polymeric IgA that were previously described only at the transcript level. Because it depends on sample-matched BCR sequencing rather than species-specific reagents, the workflow is extensible to other host species and respiratory pathogens, in a field where reagent scarcity has long constrained what can be measured outside of serum. Applied to the ferret, it opens the respiratory mucosa to the kind of clonal-level analysis that has until now been largely confined to blood.

## Materials and Methods

### Ferret experimental design and sample collection

#### Ferret vaccination

A pregnant, female ferret referred to as “steady-state” was sourced from Marshall Farms at embryonic day 25 to 27, approximately 2 weeks prepartum. Three days after arrival, at 12 days prepartum, she was vaccinated intramuscularly with the 2020-2021 quadrivalent Afluria vaccine delivered at 0.25 mL per thigh for a total of 0.5 mL, equivalent to the standard adult dose, under sedation as described below. The vaccine contained HA from A/Victoria/2454/2019 IVR-207, A/Hong Kong/2671/2019 IVR-208, B/Victoria/705/2018 BVR-11 (a B/Washington/02/2019-like virus), and B/Phuket/3073/2013 BVR-1B. She was administered a booster of the same vaccine, dose, and volume at 16 days postpartum (**Fig. S1**). This experiment was approved by the Institutional Animal Care and Use Committee (IACUC) at Duke University (A225-20-11). **Figure S1** was created with BioRender.com.

#### Ferret infection

The male ferret referred to as “infected”, was challenged with 1×10^7^ PFU influenza virus A/Netherlands/602/2009 in 1 mL total volume, administered as 0.5 mL per nare under sedation as described below, in an ABSL-2 facility at Case Western Reserve University (**Fig. S1**). This experiment was approved by the Institutional Animal Care and Use Committee (IACUC) at Case Western Reserve University (2022-0090).

#### Sample collections

were performed at weeks 0 (12 days prepartum), 4 (16 days postpartum), 6, 8, 10, and 12 (necropsy, 8.6 weeks post boost) in the ferret dam. The dam was not handled at week 2 to avoid disturbance around parturition. In the infected male ferret, samples were collected at 0, 7, 14, and 28 (necropsy) DPI. Sample collections were performed under sedation with midazolam (0.5 mg/kg) and dexmedotomidine (0.5 mg/mL; 0.05 mL for animals under 1 kg, 0.1 mL for animals over 1 kg) both delivered intramuscularly, with anesthesia maintained using 2% isoflurane. Blood was collected by venipuncture from the cranial vena cava into additive-free tubes for serum and into EDTA coated tubes for whole blood. Oral swabs were placed into 1 mL of PBS. Nasal washes were performed by instilling 0.5 mL of PBS into each nare and allowing the liquid to drip back into the collection tube. Milk was expressed from all available active teats (0.2-1 mL total volume) into a microcentrifuge tube. Kits were bled after weaning at 6 weeks of age, and were euthanized under anesthesia with pentobarbital sodium (390 mg/mL; 0.5 mL) administered via the cranial vena cava. The dam was euthanized by the same method at necropsy (390 mg/mL; 1 mL). Not all longitudinal samples were used in this study; the biofluid samples used are noted in **Fig. S1**.

#### Non-terminal bronchoalveolar lavage (BAL) sample collection

Non-terminal BAL was performed at each timepoint in the infected adult male ferret. Under sedation as described above, a laryngoscope was placed and 100 μL of lidocaine was applied to the trachea. An endotracheal tube with stylet was guided into the tracheal opening, and the stylet was removed once the endotracheal tube was in place. A primed feeding tube was then used to flush approximately 4 mL of PBS while both tubes were held in position. The flush was immediately aspirated back into the syringe, yielding a final BAL volume of 1-2 mL.

#### General sample processing

Serum collection tubes were centrifuged at 900 × g for 10 minutes at 20°C, and the supernatant transferred and centrifuged again at 2,000 × g for 15 minutes at 20°C. Serum was stored at -80°C. Oral and nasal secretions were centrifuged at 4,000 × g for 10 minutes at 4°C and supernatants stored at -80°C. The resulting cell pellets were resuspended in TRIzol and stored in liquid nitrogen. Milk was diluted 1:1 in PBS and centrifuged at 1,200 × g for 15 minutes at 4°C. The aqueous layer between the cell pellet and the fat layer was collected by pipette, transferred to a SpinX centrifuge tube filter (0.22 µm cellulose acetate, Corning, Corning, NY), and centrifuged at 15,000 × g for 15 minutes at 4°C to remove residual lipid. The final filtrate was stored at -80°C.

#### Lungs

Lungs were perfused by first cutting the renal artery, followed by insertion of an 18 G infusion set into the lower right ventricle of the heart. The heart was flushed with 60 mL of PBS via the infusion site three times total. Following perfusion, an approximately 2 cm³ section of perfused lung was placed into a 50 mL collection tube containing R-10 (RPMI-1640 with 10% FBS). The tissue was cut into smaller sections and placed in a new 50 mL tube containing 25 mL of digestion buffer (HBSS with 2% FBS, 50 mM MgCl_2_, 100 mM CaCl_2_, 67 mg collagenase IV [Gibco], and 3.27 mg DNase I [Sigma-Aldrich]) and incubated at 37°C for one hour. The digested lung tissue was then split into two gentleMACS C-tubes at 12.5 mL per tube and dissociated using program B. The dissociated tissue suspension was filtered through a 100 μm strainer followed by a second filtration through a 70 μm strainer, and this sequence repeated twice more. The filtered cell suspension was layered over 15 mL of HISTOPAQUE-1083 (Sigma Aldrich) in a 50 mL conical tube and centrifuged at 400 x g for 30 minutes at room temperature. The buffy coat was collected, washed with 25 mL of R-10, and centrifuged at 400 x g for 10 minutes at room temperature. Red blood cells were lysed by resuspending the cell pellet in 5 mL ACK Lysing Buffer (Gibco) for 5 minutes at room temperature, after which the lysing buffer was inactivated with excess R-10. The cells were pelleted at 400 x g for 5 minutes at room temperature, counted, and cryopreserved at a minimum of 1 x 10^6^ cells/mL in freezing medium (10% DMSO in FBS) at -80°C overnight and transferred to liquid nitrogen.

#### Intestine

Approximately 10 cm pieces of mid-to-distal jejunum were removed, opened longitudinally, cut into three strips of approximately 3 cm, and rinsed several times with R-10. Residual contents were removed with a spatula and the tissue was swirled in a beaker filled with R-10. The small intestinal pieces were placed in a 50 mL conical tube with 20 mL digestive enzyme solution (1.5 mg/mL DL-dithiothreitol in R-10) and shaken at 100 x rpm at 37°C for 30 minutes. The digested intestinal pieces were placed in MACS tubes with 10 mL of collagenase solution (0.5 mg/mL collagenase II in R-10) and dissociated using program B. This homogenate was transferred to a new 50 mL conical tube with 50 mL collagenase solution and shaken at 200 rpm on an orbital plate shaker inside a 37°C incubator for 20 minutes. The supernatant was then filtered into a new 50 mL conical tube and centrifuged at 900 x g for 10 minutes at room temperature. The pellet was resuspended in 10 to 20 mL of R-10. A discontinuous Percoll gradient was prepared by adding 7.5 mL of 35% Percoll (Sigma Aldrich) to a new 50 mL tube, underlaying 7.5 mL of 65% Percoll, and layering the cell suspension on top. The gradient was centrifuged at 900 x g for 25 minutes at room temperature with the brake off. Cells at the 35/65% interface were collected, resuspended in 20 mL of PBS-F (PBS with 2% FBS), and centrifuged at 400 x g for 5 minutes at room temperature. Red blood cells were lysed with ACK Lysing Buffer for 5 minutes and inactivated with 20 mL PBS-F, then centrifuged at 400 x g rpm for 5 minutes at room temperature. Cells were resuspended in 5 to 10 mL of R-10, counted, and cryopreserved at a minimum of 1x10^6^ cells/mL in freezing medium at -80°C overnight before transfer to liquid nitrogen.

#### Terminal BAL processing

Upon necropsy, the trachea was exposed and a 14 G catheter was inserted into the trachea and advanced to the carina at the base of the bronchus, then secured with a suture. Thirty mL of PBS was flushed into the catheter and approximately 20 mL was drawn back into the syringe for collection of BAL fluid. This was repeated two to three more times, yielding 60 to 80 mL of pooled BAL fluid per animal. The BAL fluid was centrifuged at 1,000 x g for 10 minutes at room temperature, and the supernatant was collected and stored at -80°C. The cell pellet was resuspended in approximately 5 mL of R-10, counted, and cryopreserved at a minimum of 1×10^6^ cells/mL in freezing medium at -80°C overnight before transfer to liquid nitrogen.

#### Lymph nodes

Paratracheal lymph nodes were collected and placed into a 50 mL conical tube filled with R-10. Adherent connective tissue and fat were trimmed away, and each node was then placed in a sterile petri dish, pierced, and dispersed with sterile scalpels. The expelled cells were aspirated and passed through a 70 μm strainer atop a sterile 50 mL conical tube. The petri dish was then washed with 10 mL processing media (RPMI-1640, 10% FBS, 1% penicillin/streptomycin, 50 μg/mL gentamicin) and passed through a 70 μm strainer atop a sterile 50 mL conical tube. Remaining lymph node fragments were retrieved from the strainer, returned to the petri dish, and ground using the rubber plunger of a 3 mL syringe. The dish was washed with a further 10 mL of processing medium, and the suspension was passed through the same 70 μm strainer into the 50 mL collection tube. Collected lymph node cells were layered slowly over 15 mL Ficoll-Paque PLUS 1.078 (Cytiva) and centrifuged at 2,000 x g for 5 minutes at room temperature with no brake. The mononuclear cell band was collected, transferred to a clean 50 mL conical tube, and brought to 45 mL with PBS-F. The suspension was centrifuged at 400 x rpm for 5 minutes at room temperature, and the pellet was resuspended in 2 to 5 mL of R-10, counted, and cryopreserved at a minimum of 1x10^6^ cells/mL in freezing medium at -80°C overnight before transfer to liquid nitrogen.

#### Nasal turbinates

Nasal turbinates were collected by inserting forceps into the nare and removing turbinate tissue from throughout the nasal cavity by twisting and pulling. Recovery was facilitated by flushing approximately 5 mL of R-10 into the nares, collected into the 50 mL conical tube filled with R-10. Tissue was minced and passed through a 70um filter atop a 50mL conical tube. The filtered nasal turbinate cells were then centrifuged at 400 x g at room temperature for 5 minutes. The cell pellet was resuspended in R-10 and centrifuged again at 400 x g at room temperature for 5 minutes. The cell pellet was resuspended in 2 to 5mL of R-10, counted, and cryopreserved at a minimum of 1 × 10^6^ cells/m in freezing medium overnight at – 80°C before transfer to liquid nitrogen.

#### PBMC

After whole blood collection in an EDTA-coated tube, equal parts whole blood and R-10 (up to 4 mL total volume). Four mL room temperature Ficoll-Paque PLUS 1.078 was placed into a new 15 mL conical tube, and the 1:1 whole blood:R-10 mixture was slowly layered over the Ficoll. The suspension was centrifuged at 400 x g for 30 minutes at 20°C with the brake off. The buffy coat was collected with a transfer pipette, transferred to a new 50 mL conical tube, and brought to 13 mL with R-10. The suspension was centrifuged at 500 x g for 10 minutes at 20°C. Red blood cells were lysed with ACK Lysis Buffer for 5 minutes, inactivated with 45 mL of PBS-F, and centrifuged at 500 x g at room temperature for 5 minutes. The pellet was resuspended in 1× PBS and centrifuged at 500 x g for 10 minutes at 20°C. The pellet was resuspended in 2 to 5 mL of R-10, counted, and cryopreserved at a minimum of 1×10^6^ cells/mL in freezing medium at -80°C overnight before transfer to liquid nitrogen.

### VH library construction for proteomic database design

Cryopreserved cell samples from the “steady-state” and “infected” ferret were thawed from -150°C, counted, and resuspended in 1 mL TRIzol for mRNA extraction. Lysed cell solutions were then added to a phase lock tube (Quanta 5PRIME Phase Lock Heavy Gel Tubes, 2302830) along with 200 μL chloroform, mixed, incubated at room temperature for 5 minutes, and centrifuged at 12,000 x g for 10 minutes at room temperature. The top aqueous phase was then collected, combined with an equal volume of 70% ethanol, and used with an RNeasy Mini Kit (Qiagen, 74104) to isolate mRNA per the manufacturer’s instructions.

100-500 ng of mRNA product was used for synthesis of cDNA using the SuperScript™ IV First-Strand Synthesis System (Invitrogen, 18091050) depending on mRNA recovery (see **Table S1**). This cDNA was used as template in VH-amplification reactions. Degenerate PCR primers targeting published germline ferret V gene framework 1 regions were designed using the automated workflow available on GitHub (https://github.com/LukeHebert/bcrseq_primers, **Table S5**). VH amplicons were generated using multiplexed VH-forward primers and either isotype-agnostic or isotype-specific reverse primers, split into separate PCR reactions: IgA, IgG, and IgM. Isotype-agnostic (using an IGHJ reverse primer) amplicons were sequenced for the steady-state ferret. For the infected ferret, 2,000 ng of IgA, IgG, and IgM BCR amplicons were sequenced separately. Following concentration and gel purification, 200-2,000 ng of amplicon (**Table S1**) was sequenced on an Illumina NextSeq 2000 platform using 2 × 300 bp paired-end reads, targeting ∼2.5 million reads per amplicon.

FASTQ files generated from BCR-Seq were processed using IgBLAST^50^ and in-house computational pipelines, as described previously^23^. Briefly, raw sequencing reads were assembled into full-length immunoglobulin heavy chain sequences, and then filtered to remove low quality, incomplete, and/or non immunoglobulin sequences. Immunoglobulin sequences were annotated for V(D)J gene usage and CDRH3 sequence using IgBLAST with our in-house ferret immunoglobulin germline gene reference database^23^. Following sequence assembly and annotation, unique immunoglobulin sequences were clustered into putative B cell lineages using single-linkage hierarchical clustering based on 90% CDRH3 nucleotide identity, as described previously for human and ferret^23,25^. Note that clustering was performed using combined tissue-specific databases (with tissue metadata maintained) for each ferret, to identify shared clonotypes across tissues. Proteomic search databases were generated by translating IgBLAST-annotated reads into FASTA files with appended IgG- and IgA-extensions CH1 region extensions for *in silico* proteomic digestion in downstream analysis. These databases were used as custom search databases for LC-MS/MS to identify peptides corresponding to BCR sequences (see below). The overall workflow for BCR-Seq processing, lineage assignment, and proteomic database generation is available here (https://github.com/LukeHebert/bcrseq_igseq). Plots to illustrate BCR features were generated in Graphpad Prism unless otherwise noted.

### IgG and IgA isolation from ferret serum, milk, BAL, and URT samples

To isolate IgG and IgA from ferret biofluids, 1 mL dam serum, 150 μL kit serum 60 μL dam milk, 700 μL of pooled URT washes (pooled nasal wash and oral secretion), and 200 - 850 μl BAL were used, with low volume samples (milk, BAL, and URT) necessitating careful treatment to avoid sample loss. Ferret serum was diluted 1:1 with PBS and run over a Protein A column (Thermo Fisher, 22812) and IgG was eluted 0.1 - 1.8 mL at a time using 100 mM Glycine, pH 2.5 into 35-150 μL of 1 M Tris, pH 8.0 to neutralize. IgG elutions were combined, concentrated, and buffer exchanged into PBS using a 30K MWCO spin column (Sartorius, VS04T22) and multiple centrifugations at 4000 x g in 10min intervals. To isolate ferret IgA, the flowthrough from the Protein A column was run over a CaptureSelect™ IgA XL Affinity Column (Thermo Scientific, 2943972005), and IgA eluted, concentrated, and buffer exchanged as described above. The same IgG and IgA purification methods were used for the milk and URT wash samples. IgA was purified from all biofluid samples (serum, milk, pooled URT secretions, and BAL), and IgG was purified from serum and milk. We were unable to purify a detectable level of IgG from the pooled URT samples.

To prepare immunoglobulins for LC-MS/MS analysis, 5 μg of IgG and 5 μg of IgA from each sample were individually prepared for proteomic digestion as follows. The samples were diluted in MS-grade H_2_O and an equal volume of 2,2,2-trifluoroethanol (TFE) was added to denature the proteins. 5 mM Tris(2-carboxyethyl) phosphine (TCEP) was then added to each sample for reduction, and samples were heated to 55°C for 1 hr in a dry shaker to facilitate denaturation/reduction. Following, 16.5 mM iodoacetamide (IAM) was added to each sample for alkylation and the samples were incubated for 30 minutes at room temperature in the dark.

Ferret 669571 samples were first proteolytically cleaved using a 1:50 ratio of trypsin to IgG or IgA protein, and samples were incubated at 37°C overnight to complete the reaction. Following trypsinization, the samples were brought to a pH of 2.0 for ProAlanase (Promega, VA2161) digestion, then incubated overnight at 37°C. The resulting IgG and IgA peptides were vacuum-centrifuged and resuspended in a 0.1% formic acid, 99.9% H_2_O solution. These samples were desalted (Thermo Scientific, 60109-412) and run on a Thermo Scientific Orbitrap Fusion Tribrid Mass Spectrometer (120 min run time, triplicate injections, with a blank and wash between samples).

Ferret T8575 serum IgG and IgA were denatured, reduced, and alkylated as above and then proteolytically cleaved using Alpha-lytic protease (aLP, New England Biolabs, P8113L) at a 1:50 ratio of aLP to IgG or IgA. Digestions were conducted at 37°C overnight. The reaction was quenched with 10% formic acid before vacuum-centrifugation, resuspension, desalting, and run on a Thermo Scientific Orbitrap Ascend Mass Spectrometer (120 min run time, triplicate injections, with a blank and wash between samples).

BAL IgG was digested from SDS-PAGE using an Alpha-lytic protease (New England Biolabs, P8113L) in-gel digestion protocol prior to mass spectrometry. For in-gel digestion, IgG was run on an SDS-PAGE on a mini protein gel (Thermo Fisher, NW04120BOX) in SDS-PAGE running buffer (Thermo Fisher, B000202) against a protein ladder for 10 min at 200V, then the gel was stained using a Power Blotter System (Thermo Fisher, PB0012). The resulting band around 150kDa MW was excised and prepared for in-gel digestion as follows. The band was washed with 250 μL of water, incubated with 200 μL acetonitrile (ACN, Thermo Fisher, A955-4), then incubated with 10 mM TECP (Thermo Scientific, 77720) in 50 mM NH_4_HCO_3_ (Sigma, 09830) at 37°C with shaking at 1000 rpm for 1 hour. The TCEP was removed and the gel was incubated with 200 μL ACN, then incubated with 40 mM CAA (chloroacetamide, Millipore-Sigma, C0267) (in 50 mM NH_4_HCO_3_) at room temperature in the dark with shaking. IAA was removed, the gel was incubated with ACN until visible gel shrinkage, then the gel was incubated with 50mM NH_4_HCO_3_ for 15 min. This step was repeated twice. During this incubation and wash period, aLP was prepared in cold 50 mM NH_4_HCO_3_ (10 ng/μg) and after washing, the gel was incubated with the protease for 1 hour on ice, then incubated at 37°C overnight. The next day the supernatant was collected, then the 2^nd^ and 3^rd^ supernatants are collected following a 50% ACN + 0.1% TFA incubation for 15 min, and finally the 3^rd^ incubation with can for 10 min. The three supernatants were combined, and the samples were dried using vacuum centrifugation.

The resulting dried sample was then resuspended in 0.1% TFA in 99.9% H_2_O and submitted for a run on the Thermo Scientific Orbitrap Ascend Mass Spectrometer. The digested peptides were separated by online reversed phase chromatography on a Vanquish Neo UHPLC system (Thermo Fisher Scientific, Easy Spray PepMap RSLC c18 column, 75 μm*25 cm) coupled to a Thermo Scientific Orbitrap Ascend mass spectrometer. Samples were eluted over a 120 min gradient from 0 to 45% acetonitrile at a flow rate of 0.3 μL/min. Peptides were analyzed with a resolution setting of 120,000 in Orbitrap in MS1. MS1 scans were obtained with a standard automatic gain control (AGC) target, a maximum injection time of 60 ms, and a scan range of 400–1,600. The precursors were selected with a 1.6 m/z window and fragmented by high-energy collision dissociation (HCD at 27% normalized collision energies (NCE)). MS2 scans were acquired in Ion Trap with standard AGC target. Figures to illustrate proteomic antibody lineage features were generated in GraphPad Prism unless otherwise noted.

### Proteomic identification of two IgG subclasses in ferret serum

To prepare serum IgG for LC-MS/MS, 3 μg of IgG from the infected ferret was loaded on SDS-PAGE for in-gel digestion as described above, with trypsin or Alpha-lytic protease. A bottom-up FASTA search database comprised of ferret constant region sequences from IMGT (ImMunoGeneTics^51^), but updated without the guanine-insertion in CH1, as identified in our previous ferret transcript data^23^, was used to identify IgG2 and IgG4-specific peptides from raw LC-MS/MS data. The resulting high-confidence PSMs were exported, and the total extracted ion chromatograms (XIC) were used to determine relative abundance of the IgG2 and IgG4-specific peptides in the digested IgG sample. Only peptides that mapped to the hinge or CH2 regions of IgG2 and IgG4 were used for relative quantification of the subclasses. Subclass alignment and peptide mapping figure was created using RStudio.

### Ferret IgG2 and IgG4 Percent Identity Matrices against human, dog, and mouse IgG

Ferret IgG2 and IgG4 amino acid sequences (IMGT, accession BK063796^51^) were aligned to human, mouse, and dog IgG subclasses sourced from IMGT and Uniprot (mouse IgG1: P01868; IgG2a: P01865; IgG2b:P01867; IgG3:P03987; human IgG1:P01857; IgG2:P01859; IgG3:P01860; IgG4:P01861; dog IgG1: AF354264; IgG2*01: IMGT000001; IgG2*02: AF354265; IgG3: AF354266) using ClustalOmega^52^, and the resulting percent identity matrices were collected to compare homology across species and constant regions.

### Ferret IgG2 and IgG4 structural predictions

Structures of ferret IgG2 and IgG4 heavy chains were predicted using AlphaFold 3.0 software^53^. The amino acid sequences corresponding to CH1, hinge (H), CH2, and CH3 of the heavy chain were obtained from IMGT, accession BK063796^51^. However, the IgG2 CH1 sequence was modified to remove the guanine insertion documented in IMGT’s database, making it a functional gene sequence, as has been described previously^15,16^. The prediction template modeling score (pTM) provided by AlphaFold 3.0, was used to evaluate the confidence of the predicted models. All predictions received a pTM score > 0.8 (IgG2: CH1, 0.82; CH2: 0.82; CH3: 0.88; IgG4: CH1, 0.81; CH2, 0.85; CH3, 0.88). Models with the highest-ranking score were selected and the final antibody structure was visually analyzed in ChimeraX 1.8 software^54^. 3D homology structural alignments were performed using human IgG1 models from Protein Data Bank entires5JII (Fc) and 7FAB (Fab) as reference^55,56^. The root-mean-square deviation (RSMD) and sequence alignment score were used to quantitatively assess the structural similarity between the predicted models and the human IgG1 PDB structure (**Table S4**).

### Monomeric, dimeric, and secretory IgA identification in ferret serum and BAL

IgG and IgA from steady-state ferret BAL and serum were analyzed using a Refeyn TwoMP mass photometer. Briefly, samples were prepared at 100 nM. 1 µM beta-amylase and 300 nM thyroglobulin were used to establish mass calibration curve (R^2^=0.99). After mounting sample well cassette (Refeyn, cat# MP-CON-41005) and carrier slides (Refeyn, cat# MP-CON21009) onto the objective lens, 1.5 µl sample was spiked into the well pre-loaded with 18.5 µl PBS. Using Refeyn AcquireMP software, data was collected at a final concentration of 7.5 nM in a pre-defined regular image size for 1-3 min. A calibration curve was applied to the recorded .mpr data and the raw histogram was fitted to Gaussian curves and analyzed by Refeyn DiscoverMP software.

### Polymeric immunoglobulin receptor (pIgR) and J chain alignments

The ferret pIgR and J chain amino acid sequences were predicted by NCBI Gnomon; pIgR accession XP_004756245.1, J chain accession XP_004766376.1. Ferret pIgR was aligned to the following human, mouse, and dog pIgR sequences: P01833, O70570, and A0A8I3MFY4, respectively. Ferret J chain was aligned to the following human, mouse, and dog J chain sequences: P01591, P01592, and A0A8I3RW25, respectively. Amino acid sequence alignments and percent identity calculations were performed in Clustal Omega^57^. Percent identity matrices were generated in Graphpad Prism (**Fig. 4, S6**). The secretory, transmembrane, and cytoplasmic domains of pIgR were annotated using SignalP 6.0 and Phobius with the ferret pIgR sequence^58,59^. D1-D5 were annotated after alignment to human pIgR, using the annotations from the human Uniprot accession.

### Recombinant ferret IgA production

Ferret IgA heavy chain (IGHA*01; IMGT/GENE-DB accession BK063796), lambda light chain constant region (IGLC; IMGT/GENE-DB accession BK068009), and J chain (JCHAIN; *Mustela putorius furo* reference genome assembly GCF_011764305.1, accession XP_004766376.1) sequences were codon-optimized, synthesized (GenScript), and cloned into pcDNA3.4 (ThermoFisher) with a C-terminal FLAG tag on the heavy chain. The variable regions were derived from the human broadly neutralizing anti-hemagglutinin antibody CR9114^33^ and paired with ferret IgA and IgL constant regions. Expi293F cells were maintained in Expi293 Expression Medium at 37°C in a humidified atmosphere of 8% CO_2_ with shaking and diluted to 3 × 10⁶ cells/mL on the day of transfection. ExpiFectamine 293 and plasmid DNA complexes were prepared according to the manufacturer’s instructions using 1.0 µg total DNA per mL of culture, at heavy chain:light chain:J chain plasmid ratios of 1:1:6 and 3:3:1. ExpiFectamine 293 Transfection Enhancers 1 and 2 were added 22 h post transfection and cultures were returned to the incubator. Supernatants were harvested 7 days post transfection by centrifugation at 5,000 × g for 30 minutes at 4°C, followed by filtration through a 0.22 µm filter. All transfection reagents and expression media were from ThermoFisher.

#### Purification

Clarified supernatants were applied by gravity flow to anti-DYKDDDDK G1 affinity resin (GenScript, L00432) equilibrated with 50 mM Tris-HCl, 150 mM NaCl, pH 7.4, using three bed volumes of equilibration buffer applied three times. Supernatant was passed over the column 3 times. The column was washed with 15 bed volumes of equilibration buffer (50 mM Tris-HCl, 150 mM NaCl, pH 7.4) and allowed to drain completely. Bound IgA was eluted with neutral elution buffer (3.5 M NaCl, pH 7.4) according to the manufacturer’s instructions. Supernatant, flow through, and elution fractions were retained for analysis. Eluates were buffer exchanged into PBS, pH 7.4, using a 50 kDa MWCO spin concentrator (Pierce Protein Concentrator PES, 88539). Protein concentration was determined by A280 on a NanoDrop (ThermoFisher).

#### SDS-PAGE and immunoblot

Samples were prepared under non-reducing conditions in Novex Tris-Glycine Native Sample Buffer (2X) (ThermoFisher, LC2673). Ten µL of each supernatant, flow through and elution fraction were separated on duplicate NuPAGE 3 to 8% Tris-Acetate gels (ThermoFisher, TA03810BOX) in Tris-Acetate SDS running buffer at 150 V for 3 h, alongside Precision Plus Protein Kaleidoscope prestained standards (Bio-Rad, 1610375). Proteins were transferred to 0.2 µm nitrocellulose (Bio-Rad, 1620112) in 25 mM bicine, 25 mM bis-Tris, 1 mM EDTA, pH 7.2, at 25 V for 2 h, and membranes were blocked in Intercept (TBS) blocking buffer (LI-COR, 927-60001) for 1 h at room temperature.

The two membranes were probed separately. One was incubated with mouse anti-FLAG (clone 8H6A10, Proteintech, 66008-4-Ig) at 1:5,000 and the other with goat anti-dog IgA (Bethyl, A40-104P) at 1:5,000, for 1 h at room temperature. Membranes were washed three times in TBST and incubated with goat anti-mouse IRDye 680RD (LI-COR, 926-68070) and donkey anti-goat IRDye 800CW (LI-COR, 926-32214), respectively, at 1:5,000 for 1 h at room temperature protected from light. After three final washes, membranes were imaged on an Odyssey Classic imager (LI-COR) at medium resolution with channel intensities of 3 and 3.5 for the 680 and 800 channels, respectively. Brightness adjustments were linear and applied uniformly to the whole image.

#### HA-specific IgA ELISA

384-well flat-bottom plates (Corning) were coated with 2 µg/mL recombinant hemagglutinin from A/California/07/2009 (H1N1) (eEnzyme) in KPL coating buffer (SeraCare) overnight at 4°C. Plates were washed once with wash buffer (1× PBS, 0.1% Tween 20) and blocked with blocking buffer (PBS, 4% whey protein, 15% goat serum, 0.5% Tween 20) for 1 h at room temperature. Purified recombinant ferret IgA (combined 1:1:6 and 3:3:1 eluates) was serially diluted 3-fold in blocking buffer from a starting dilution of 1:100 and added at 10 µL per well for 2 h at room temperature. After washing, bound IgA was detected with HRP-conjugated goat anti-dog IgA (Bethyl, A40-104P) at 1:1,000 for 1 h at room temperature. Plates were developed with SureBlue TMB substrate (SeraCare) for 2 min in the dark, the reaction was stopped with stop solution (SeraCare), and absorbance was read at 450 nm on a Cytation 1 reader (Agilent BioTek). Data are presented as mean ± SD of two technical replicates.

### HA-specific serum IgG isolation

To purify HA-specific IgG, we used 1 mg of total IgG (purified as above) from the steady-state ferret and 300 μg total IgG from the infected ferret. 500 μg recombinant hemagglutinin (HA) antigens were conjugated to 30 μg of NHS-EDC resin (Thermo Fisher Scientific, 26196). B/Washington/02/2019 (Native Antigen, SKU: REC31953) rHA was used for the steady-state and A/Netherlands/602/2009 (provided by the Guthmiller lab) rHA was used for the infected ferret. HA antigens were conjugated to activated NHS resin at 4°C with rocking, then washed using PBS and blocked using 1 mL 1M ethanolamine, pH 8.2, with rocking at room temperature for 1 hour. The blocked antigen-NHS resin was then washed 12 times with PBS using a Pierce spin column (Thermo Fisher Scientific, 89879), and then the total IgG (1 mg or 300 μg, as noted above) was added. The resin-IgG slurry was rotated for one hour at room temperature. Flowthrough (containing nonspecific IgG) was collected after centrifugation at1000 x g for 1 min at room temperature twice. The resin-HA-IgG slurry was washed 12X with PBS, with centrifugation at 1,000 g for 1 min at room temperature between washes. HA-specific IgG was eluted from the resin into low-bind protein microcentrifuge tubes in 6 elution steps using 300 μL 0.1% formic acid with centrifugation at 1000 x g for 1 min at room temperature between elutions. HA-specificity and depletion of HA-specific IgG from total was confirmed by ELISA. The column flowthrough (containing non-HA-specific IgG) and elution IgG fractions were vacuum centrifuged to evaporate the formic acid, then resuspended in MS-grade H_2_O, and brought to a neutral pH (∼7). 10 μg of non-specific IgG and all pooled elution samples (HA-specific IgG) underwent denaturation, reduction, alkylation, and protease digestion as described for bulk IgG and IgA above. Bulk and HA-specific IgG in 0.1% formic acid and 99.9% H_2_O were run on the Thermo Scientific Orbitrap Fusion Tribrid Mass Spectrometer as described above.

### Recombinant hemagglutinin expression

The ectodomain of A/Netherlands/602/2009 with a Y98F mutation, a foldon trimerization domain, AviTag, and 6×HisTag was cloned into an expression vector for recombinant HA expression. 100 μg of DNA was mixed with 500 μL of PEI in 5 mL of Freestyle 293 Expression Medium (Gibco; per 100 mL of cell culture) and co-transfected into high-density Expi293F cells for 12–18 h, after which the media was replaced with fresh Expi293 expression medium. The supernatant was harvested and clarified via centrifugation after 3 days. HA was purified from the supernatant using Ni-NTA agarose (Qiagen), followed by gravity-flow purification with disposable 10 mL columns (Pierce). The supernatant-resin mixture was added at a controlled flow rate and washed with washing buffer (20 mM NaH2PO4, 500 mM NaCl, and 20 mM imidazole at pH 7.4) and elution buffer (20 mM NaH2PO4, 500 mM NaCl, and 500 mM imidazole at pH 7.4). The eluate was collected, buffer-exchanged, and concentrated using an Amicon Ultra Centrifugal filter (Sigma) with 1× PBS. The protein concentration was measured with a Qubit Protein Broad Range Assay (Thermofisher) and stored at −80°C until used in downstream experiments.

### Proteomic identification of IgG and IgA lineages from serum, milk, URT secretions, and BAL

Raw LC-MS/MS files were analyzed in Proteome Discoverer (PD) v2.5, and tandem mass spectra were searched against the corresponding custom proteomic FASTA database described above. The BCR-derived databases contained predicted immunoglobulin heavy-chain protein sequences identified from each ferret and tissue, allowing experimentally observed peptide sequences to be matched to antibody sequences represented in the corresponding BCR repertoire.

Because the two ferrets were analyzed using different proteolytic digestion strategies, the PD processing workflows were configured according to the protease used for each sample. For ferret 669571 (“steady-state”), proteins were digested using trypsin, which cleaves primarily C-terminal to lysine (K) and arginine (R), followed by digestion with ProAlanase, which preferentially cleaves C-terminal to proline (P) and alanine (A). For ferret T8575 (“infected”), proteins were digested using Alpha-lytic protease, which preferentially cleaves C-terminal to threonine (T), alanine (A), serine (S), and valine (V). The appropriate proteolytic specificities were incorporated into the corresponding database search parameters to enable identification of peptides generated by each digestion strategy. The protease digestion strategies are illustrated in **Fig. S4**. We initially selected sequential trypsin and ProAlanase digestion for ferret 669571, but following optimization with Alpha-lytic protease for ferret T8575, we chose to use Alpha-lytic protease because it gave better CDRH3 coverage (**Fig. S4**). A detailed comparison of trypsin and Alpha-lytic protease digestion using IgG from the infected ferret serum is also available in **Table S6**.

For peptide identification, MS/MS spectra were searched using the Sequest HT node against the corresponding BCR-derived FASTA database and the provided contaminant protein database. Sequest HT scores candidate peptide spectrum matches (PSM) based on the agreement between experimentally observed and theoretically predicted fragment ions. The Minora Feature Detector was used to detect chromatographic features in the LC-MS data and associate these features with identified PSM, enabling subsequent quantification of peptide precursor ion signal (extracted ion chromatogram, XIC).

In the Consensus workflow, precursor ions were quantified based on chromatographic peak area. PSM were subsequently filtered using the Peptide and Protein Filter node to exclude contaminant and lower confidence peptide identifications and retain peptides meeting the specified confidence criteria.

CDRH3-containing peptides were used to identify and trace individual antibody lineages because the CDRH3 sequence provides substantial sequence diversity and therefore serves as a highly informative molecular signature of individual BCR lineages. This approach was established for human antibody repertoire proteomics^25,26^. Following proteolytic digestion, experimentally observed peptides spanning the CDRH3 and adjacent J region sequence were matched to predicted peptides in the BCR-derived protein database. CDRH3 peptide identifications were assigned to the corresponding BCR lineage based on their sequence match to BCR-derived immunoglobulin sequences. When multiple BCR sequences represented the same lineage according to the 90% CDRH3 identity criterion described above, corresponding peptide identifications were consolidated at the lineage level. XIC peak areas for CDRH3-containing peptides were used to quantify the relative representation of individual antibody lineages within each sample. Proteomic lineage abundance plots were generated in Graphpad Prism unless otherwise noted.

### Calculations to assess BCR lineage features

#### B cell diversity calculations

Calculating BCR diversity across different tissues was completed using scripts available on https://github.com/krisconnell/Ferret-Mucosal-Methods and adapted from https://github.com/DrexelSystemsImmunologyLab/diversity^27^. The scripts first take a FASTQ search database as an input, collapse different clone reads with same CDRH3 sequences into smaller clone subsections, and then outputs FASTA files that represent databases with x or more instances of each clonal lineage. The input search database used for creating this script is originally created using scripts from https://github.com/LukeHebert/bcrseq_igseq. The directory (the animal) is separated into subdirectories for each tissue, which contains FASTA files for analysis, and creates instance count thresholds based on input from the user (default 1, 2, 3, 4, 5, 10). The resulting thresholded FASTA files are run through the diversity tool provided above with a subsample default of 40 and 5 runs for empirical resampling rarefaction. This tool then calculates diversities (Shannon, Simpson, Hill), rarefaction metrics, and rarefaction curves per tissue and threshold specified.

#### BCR Lineage Thresholding

Diversities and rarefaction curves for each threshold were graphed based on diversity retention at the tissue and global level (**Fig. S2**). Absolute diversity was plotted by comparing Hill-1 effective diversity (q=0) mean and median values across all tissues, and the other represents within-tissue diversity retention, in terms of the Hill-1 diversity retained relative to the diversity measured without thresholding. The global threshold was selected in the “elbow” of the plot for both steady-state and infected ferrets, where the median and mean Hill-1 diversity values coincided (at a threshold of 3). The threshold was then applied globally to all tissues and ferrets for diversity analysis.

### Morisita-Horn similarities, Shannon and Simpson, SHM, and chord diagrams

Morisita-Horn similarities, Shannon and Simpson effective diversities, SHM, and chord diagrams were analyzed and graphed using code sourced from https://github.com/krisconnell/Ferret-Mucosal-Methods. Morisita-Horn values were calculated using the equation: 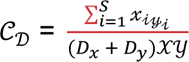 where x_i_ represents the number of times a lineage appears in tissue 1, y_i_ represents the number of times a lineage appears in tissue 2, D_x_ and D_y_ represent Simpson’s diversity indices for 1 and 2, and S represents the number of unique lineages total.

SHM was calculated using the V_identity percent determined for each read via IgBLAST. Chord diagrams were assembled using the HoloView’s Chord element as described in https://holoviews.org/reference/elements/bokeh/Chord.html. The Chord element tissue lineages are determined as the binary presence or absence of a lineage in a tissue and limits overlap to a representation of two tissues; if a lineage is present in 2+ tissues, it is represented as a single linkage for each tissue sharing component and does not show overlaps across 3-9 tissues for ease of representation.

## Data Availability

Raw sequencing data generated in this study will be deposited prior to publication in the NCBI Sequence Read Archive (SRA). Additional processed datasets and predicted ferret immunoglobulin sequences used in this study are provided in the Supplementary Information.

## Author Contributions

Conceptualization: AS, SNL, KC; Methodology: AS, SNL, KC, LSS; Investigation: KC, LSS, JP, SAK, LSH, CAM, YSP, WP, JLR, JAF, FMP; Formal analysis: KC, LSS, LHS, CAM, SAK, YSP, WP, JP; Data curation: KC, LSS; Visualization: KC, LSS, LSH, CAM, SAK, YSP, SNL, AS; Writing - original draft: KC, AS; Writing – review and editing: LSS, SNL, JDA, GG, JAF, SAK, JP; Resources: GG, JJG, ABW; Supervision: SNL, AS; Funding acquisition: SNL, AS.

## Acknowledgements

We would like to thank the Genomic Sequencing and Analysis Facility (RRID# SCR_021713) for NGS support and the Biological Mass Spectrometry Facility (RRID# SCR_021728) at UT Austin, Center for Biomedical Research Support.

