## Supplemental Figures and Tables for "Integrated antibody proteomics and B cell receptor sequencing to trace clonal lineages across mucosal and systemic compartments"

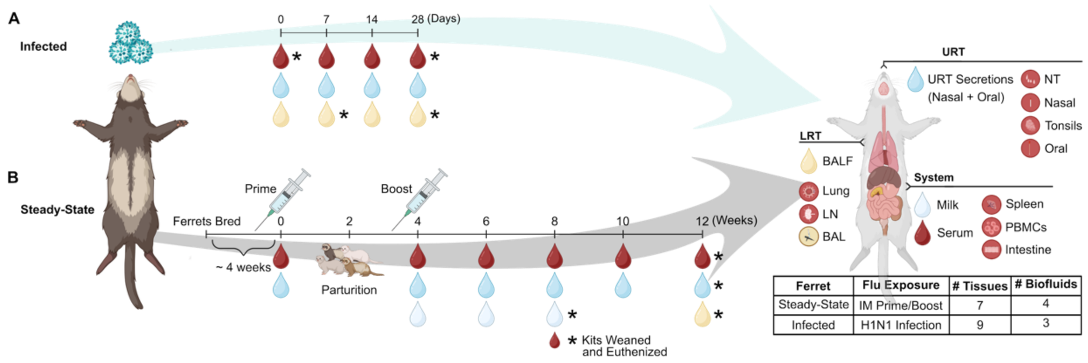


| Ferret | Flu Exposure | # Tissues | # Biofluids |
| --- | --- | --- | --- |
| Steady-State | IM Prime/Boost | 7 | 4 |
| Infected | H1N1 Infection | 9 | 3 |

**Supplemental Figure S1**: **Ferret trial study timeline**. (**A**) The adult male ferret (“infected”) was inoculated with $1x10^7$ PFU/mL A/Netherlands (0 DPI) and samples were collected at 7, 14, and 28 DPI (necropsy). Samples collected throughout the study were serum, upper respiratory tract (URT) secretions, and non-terminal bronchoalveolar lavage fluid (BALF). (**B**) The pregnant and lactating dam (“steady-state”) was immunized with 0.25mL 2020-2021 Afluria vaccine intramuscularly 2 weeks prepartum (Week 0) and boosted 2 weeks postpartum (Week 4), with samples collected every two weeks under euthanasia (Week 12). Samples collected throughout the study were serum, URT, and milk. At necropsy, the following tissues and biofluids were collected from both ferrets– URT: nasal turbinates (NT), tonsils, and URT secretions; lower respiratory tract: lungs, paratracheal lymph nodes (LN), and BALF; and systemic: spleen, PBMCs, and intestines, along with milk (“steady-state” ferret) and serum. Tissues were processed to isolate immune cells and biofluids were processed to isolate antibodies. Kits from the steady-state dam were euthanized upon weaning (Week 8) and serum was also collected.

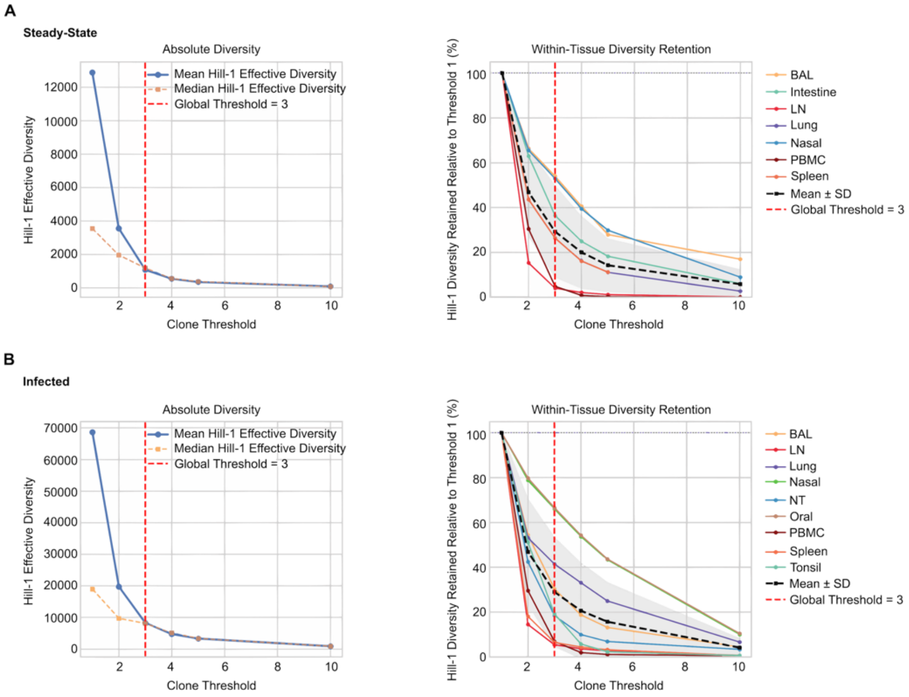


**Supplemental Figure S2. Threshold determination for tissue-specific BCR libraries**. A comparison of tested thresholds (1, 2, 3, 4, 5, 10) for appropriate diversity analyses in the steady-state (**A**) and infected (**B**) ferret. Absolute diversity in terms of mean and median $q = 1$ displayed at the ferret level (left) with a threshold of 3 selected at the “elbow” of the plot and the intersection between median and mean diversity values with changing diversities. Tissue-specific diversity retention at the tested thresholds as a percentage of retained $q = 1$ diversity at a threshold of 1 (right). Global threshold is highlighted as a dashed red line (threshold = 3), with the mean diversity retention across tissues represented as a dashed black line.

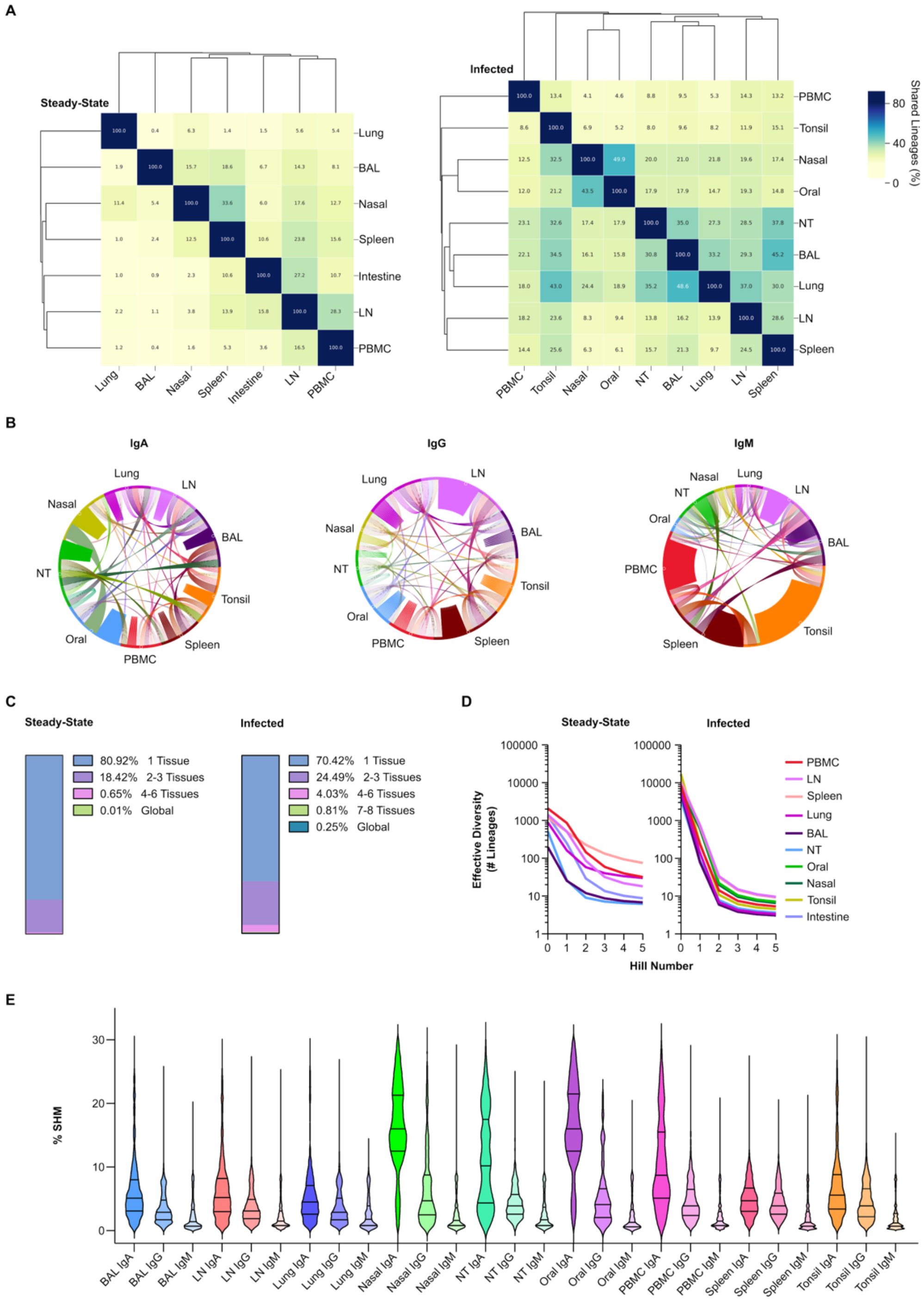


**Supplemental Figure S3. Features of global BCR repertoires.** (**A**) BCR lineage sharing in terms of percentages of total tissue repertoires between tissue pairs in the steady-state (left) and infected ferret (right). Lineages from the leftmost tissue that are also identified in the corresponding bottom tissue are divided by the total number of lineages discovered in the leftmost tissue, and the reported value represents the percentage of the leftmost tissue repertoire that is shared with the bottom tissue repertoire, preserving directionality. (**B**) IgA, IgG, and IgM shared BCR lineages in the infected ferret. The chords connect shared tissue lineages and are determined as the binary presence or absence of a lineage in a tissue. Chord diagrams were assembled using a HoloView chord element Python package. (**C**) Single-tissue, 2-3 tissue, 4-6 tissue, 7-9 tissue, and global tissue BCR lineage proportions in steady-state and infected ferrets. (**D**) Effective diversities based on Hill numbers of order 0-5 for each tissue-specific BCR repertoire. (**E**) Somatic hypermutation (SHM) of VH transcripts relative to germline IGHV gene sequences across IgA, IgG, and IgM from the infected ferret.

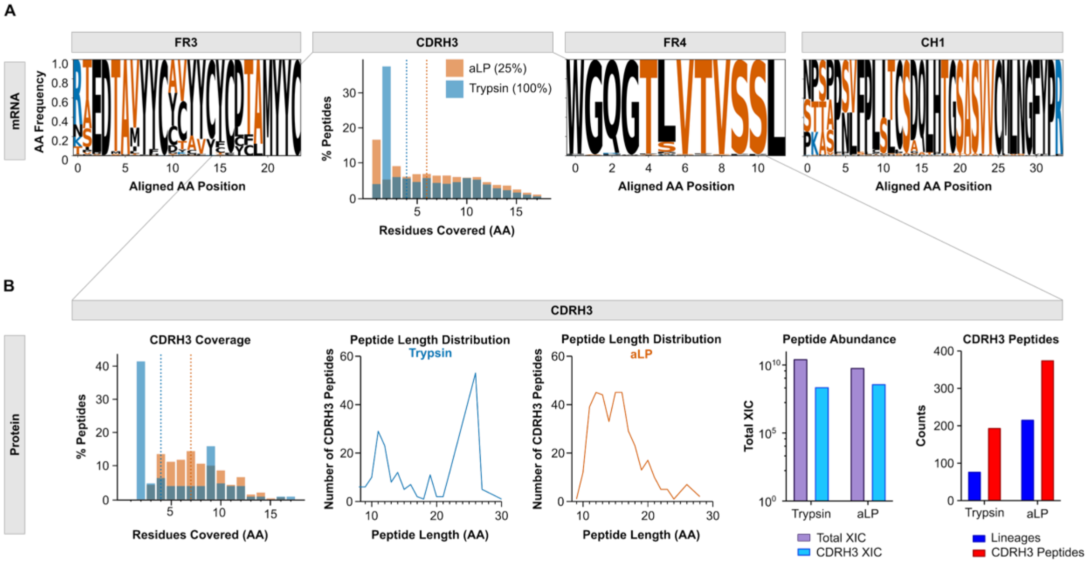


**Supplemental Figure S4. Antibody recovery and protease selection for LC-MS/MS.** Simulated and empirical CDRH3 peptide coverage following antibody digestion by Alpha-lytic protease or trypsin. (**A**) Logos plots depict the residue frequencies of aligned, *in silico* translated B cell receptor heavy chain transcript sequences from the infected ferret tissue (all nine tissue databases combined). The region spanning the CDRH3 fingerprint is shown: framework 3 through the first C exon. Trypsin cut site residues are colored in blue and Alpha-lytic protease cut sites in orange. The histogram depicts CDRH3-covering peptide frequencies from a simulated digestion of translated mRNA data assuming a 100% cleavage rate for trypsin (blue) and 25% cleavage rate by Alpha-lytic protease (orange) based on lower cleavage efficiencies observed using Alpha-lytic proteases in-house, with medians as dotted lines. (**B**) Empirical CDRH3-covering peptides identified using our LC-MS/MS approach with the infected ferret serum IgG, digested with trypsin or Alpha-lytic protease. The histogram (left) shows measured CDRH3 residue coverage, with trypsin products in blue and Alpha-lytic protease products in orange. CDRH3 peptide size distribution plots (middle two) are also shown for each protease. Summary bar graphs of the relative abundance of CDRH3 peptides (CDRH3 XIC and total XIC)

as well as total identified CDRH3 peptides and lineages from trypsin and Alpha-lytic protease digestions are shown at the right.

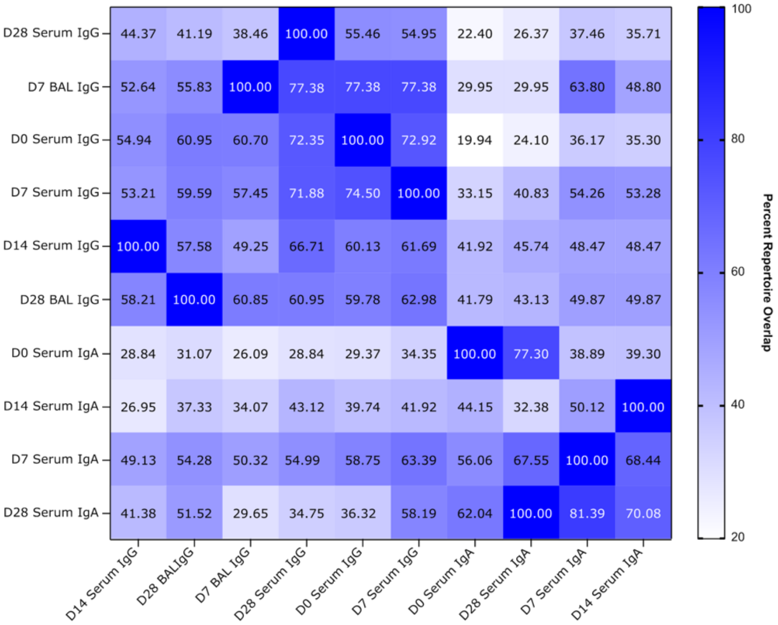


**Supplemental Figure S5. Detailed proteomic repertoire overlap in the infected ferret.** IgG and IgA lineage sharing by percent repertoire abundance (relative abundance of overlapping lineages, % XIC) across four serum timepoints (D0, D7, D14, and D28 post-infection) and two BAL timepoints (D7 and D28 post-infection).

**A**

**J chain**

```
ferret_XP_004756245.1  -MRSPLFFCGVLAIFVKAVLVTAQDGDGMTVLADNKCQCVRITSRIIPSPEDPNEDIIERNIRIIVPLNNRENISDPTSPVRTNFVYHLSDLCKKCDPVEVELDNQIVIASQSNLCDEDS   119
human_P01591           -MKNHLLFWGVLAVFIKAVHVKAQE-DERIVLVDNKCKCARITSRIIRSSEDPNEDIVERNIRIIVPLNNRENISDPTSPLRTRFVYHLSDLCKKCDPTEVELDNQIVTATQSNICDEDS   118
mouse_P01592           -MKTHLLLWGVLAIFVKAVLVTGD--DEATILADNKCMCTRVTSRIIPSTEDPNEDIVERNIRIVVPLNNRENISDPTSPLRRNFVYHLSDVCKKCDPVEVELEDQVVTATQSNICNEDD   117
dog_A0A8I3RW25         MMKNYLLFWGFLAIFVKAVLVTAQDEEERTVLVDNKCQCARITSRIIPSPDDPNEDIVERNIRIIVPLNNRENISDPTSPVRTKFVYHLSDLCKKCDLVEVELDNQVVIASQSNLCDEDT   120
                        *:. *:: *.**:*:*** *..:  :   :*.**** *.*:***** * :******:** ****:***************:* .*******:***** .****::*:* *:***:*:**

ferret_XP_004756245.1  ---ETCYTYDRNKCYTNWVPFTYGGQTKMVQTALTPDSCYPD   158
human_P01591           -ATETCYTYDRNKCYTAVVPLVYGGETKMVETALTPDACYPD   159
mouse_P01592           GVPETCYMYDRNKCYTTMVPLRYHGETKMVQAALTPDSCYPD   159
dog_A0A8I3RW25         ---ETCYTYDRNKCYTNRVPIMYGGQTKMVETALTPDSCYPD   159
                          **** ********  **: * *:****::*****:****
```

**B**

**Polymeric immunoglobulin receptor (pIgR)**

```
                              Signal                                                       D1
ferret_XP_004756245.1  MGLLFLACLLAVFPVISMKSPIFGPQEVSSVEGRSVSITCYYPDSSVNRHTRKYWCRQGAQGRCITLLSSEGYISRDYEGRANLINFPENNTFVVNIDHLTPGDSGRYKCGLGISSRGLS   120
human_P01833           MLLFVLTCLLAVFPAISTKSPIFGPEEVNSVEGNSVSITCYYPPTSVNRHTRKYWCRQGARGGCITLISSEGYVSSKYAGRANLTNFPENGTFVVNIAQLSQDDSGRYKCGLGINSRGLS   120
mouse_O70570           MRLYLFTLLVTVFSGVSTKSPIFGPQEVSSIEGDSVSITCYYPDTSVNRHTRKYWCRQGASGMCTTLISSNGYLSKEYSGRANLINFPENNTFVINIEQLTQDDTGSYKCGLGTSNRGLS   120
dog_A0A8I3MFY4         MRPLFLACLLAVFPVVSTKSPIFGPQEVNIVEGGSASITCYYPATSVNRHTRKYWCRQGAKGRCTTLISSDGYVSKDYEGRANITNFPDSSTFVMNIDHLTQNDSGRYKCGLGINSRGLS   120
                       *   .:: *::**  :* *******:**. :** *.******* :*************** * * **:**:**:* .* ****: ***:..***:** :*: .*:* ****** ..****

                                                                                             D2
ferret_XP_004756245.1  FDVNLEVLRGPGFQNDVEVYVADLHGTVTINCSFKRVNSE-RKSVCKMRGQACLTVIDSNGYVSSNYADRAEIKIAGTSQLMFSFIIKQVQLDDAGTYVCQVGNGPSAEKSKADLQVLKP   239
human_P01833           FDVSLEVSQGPGLLNDTKVYTVDLGRTVTINCPFKTENAQKRKSLYKQIGLYPVLVIDSSGYVNPNYTGRIRLDIQGTGQLLFSVVINQLRLSDAGQYLCQAGDDSNSNKKNADLQVLKP   240
mouse_O70570           FDVSLEVSQVPELPSDTHVYTKDIGRNVTIECPFKRENAPSKKSLCKKTNQSCELVIDSTEKVNPSYIGRAKLFMKGTDLTVFYVNISHLTHNDAGLYICQAGEGPSADKKNVDLQVLAP   240
dog_A0A8I3MFY4         FDVSLDVSKGPGPLGDTEVYTADLGGTVTINCPFKPENSEKKKSVCKKTDKGCVTVIDSTGEVNSDYGGRIELEIMGTDQLTFSFIIKQVQLSDAGRYVCQIGEDTIGEKSNVDLQVLKP   240
                       ***.*:* : *   .*..**. *:  .***:* **  *:  :**: *  .     ****.  *. .* .* .: : **.   * . *.::  .*** *:** *:.  .:*.:.***** *

                                                                               D3
ferret_XP_004756245.1  KTELLYGDLRGSVTFDCALGSKVKDTARFLCRKRNGKDCDVVINTLGQKAQAFEGRTLLIPKEK-GSFSVHITNLKKEDAGNYLCGTHSDGQLHEGYPTQPWQLFVNEETVMPQIPSVVK   358
human_P01833           EPELVYEDLRGSVTFHCALGPEVANVAKFLCRQSSGENCDVVVNTLGKRAPAFEGRILLNPQDKDGSFSVVITGLRKEDAGRYLCGAHSDGQLQEGSPIQAWQLFVNEESTIPRSPTVVK   360
mouse_O70570           EPELLYKDLRSSVTFECDLGREVANEAKYLCRMN-KETCDVIINTLGKRDPDFEGRILITPKDDNGRFSVLITGLRKEDAGHYQCGAHSSGLPQEGWPIQTWQLFVNEESTIPNRRSVVK   359
dog_A0A8I3MFY4         EPNLLYGDLRGSVIFDCALGSDVENMAKFLCRMSNEEACDVVINTLGKKDRSFEGRILLIPKNK-RSFSVHITNLRKEDAGNYLCGAHSDGEPQKGSPIQAWQLFVNEETVIPPSPSVVK   359
                       : :*:* ***.** *.* ** .* : *::***    : ***::****::   **** *: *::.   *** **.*:*****.* **:**.*  ::* * * ********:.:*   :***

                                                                         D4                                                         D5
ferret_XP_004756245.1  GVVGGSVAVLCPYNPKEADRLKYWCRWEDTQNGRCQPLVESAGLVEEQYNGRLTLHREPGNGTYTVILNQLTPEDAGFYWCLTNGDNRWMYTVELKIVEG--EPGLK-APKNAVAQVGET   475
human_P01833           GVAGGSVAVLCPYNRKESKSIKYWCLWEGAQNGRCPLLVDSEGWVKAQYEGRLSLLEEPGNGTFTVILNQLTSRDAGFYWCLTNGDTLWRTTVEIKIIEG--EPNLK-VPGNVTAVLGET   477
mouse_O70570           GVTGGSVAIACPYNPKESSSLKYWCRWEGDGNGHCPVLVGTQAQVQEEYEGRLALFDQPGNGTYTVILNQLTTEDAGFYWCLTNGDSRWRTTIELQVAEATREPNLEVTPQNATAVLGET   479
dog_A0A8I3MFY4         GVVGGSVAVFCPYKPKETNSLKYWCRWEDTQNGLCRSLVESDGGVTEQYEGRLALHEEPGNGTYTVILNQLTANDAGFYWCLTNGDTHWRSMVKLQVVEG--EPSLK-VPNNVTALVGET   476
                       **.*****: ***: **:. :**** **.  ** *  ** : . *  :*:***:*  :*****:******** .************. *   ::::: *.  **.*: .* *..* :***

                                                                 D5
ferret_XP_004756245.1  FKLSCHFPCKYYSFQKYWCKWSKKGCTTLPSQDEGPSQAFVNCDQKSQIISMTLNPVSEADEGWYWCGVKDGPRYGETVAVYLSVEERVKE-SQD-----ISQVDSAPGEEVVESSVREV   589
human_P01833           LKVPCHFPCKFSSYEKYWCKWNNTGCQALPSQDEGPSKAFVNCDENSRLVSLTLNLVTRADEGWYWCGVKQGHFYGETAAVYVAVEERKAAGSRDVS---LAKADAAPDEKVLDSGFREI   594
mouse_O70570           FTVSCHYPCKFYSQEKYWCKWSNKGCHILPSHDEGARQSSVSCDQSSQLVSMTLNPVSKEDEGWYWCGVKQGQTYGETTAIYIAVEERTRGSSHVNPTDANARAKVALEEEVVDSSISEK   599
dog_A0A8I3MFY4         LKLPCHFPCKYYSYEKYWCKWSNKDCKILPSQGEGPSDAFVNCDQNSQIVSLSLDPVSKEDEGWYWCGVKNGLRYGETMAVYVAVKEKVKG-SQD-----VSQVNAAPGEEAVESNVRKV   590
                       :.: **:***: * :******.:..*  ***:.**  .: *.**:.*:::*::*: *:.***********:*  **** *:*::*:*:    *:       ::.. *  *:.::*.. :

                                                                        Transmembrane                           Cytoplasmic
ferret_XP_004756245.1  ESKVIQNPRLFVDDKTVKDIGDPADGSRGSADASSSAGQS--GSSTVLVSTLVPLGLVLAAGAVAVAVLRARHRKNVDRVSIRSYRTDISMSDFENSKDFGANDNMGASPVTQETTLGGK   707
human_P01833           ENKAIQDPRLFAEEKAVADTRDQADGSRASVDSGSSEEQG--GSSRALVSTLVPLGLVLAVGAVAVGVARARHRKNVDRVSIRSYRTDISMSDFENSREFGANDNMGASSITQETSLGGK   712
mouse_O70570           ENKAIPNPGPFANEREIQNVGDQAQENRASGDAGSADGQSRSSSSKVLFSTLVPLGLVLAVGAIAVWVARVRHRKNVDRMSISSYRTDISMADFKNSRDLGGNDNMGASPDTQQTVIEGK   719
dog_A0A8I3MFY4         ESKVVQNPRLLVDNVAV-ETGDAAGGNRASVDTSSSAGQS--GTSKVLLSTLVPLGLVLAVGAVVVAVLRARHRKNVDRISIRSYRTDISMSDFENSRDFGANDNMGASQVIQETTLEGH   707
                       *.*.: :*  :.::  : :  * *  .*.* *:.*:  *.  .:* .*.***********.**:.* * *.********:** ********:**:**:::*.*******   *:* : *:

                                               Cytoplasmic
ferret_XP_004756245.1  DECGTATEGTATENIAETEEPKKAKRSSKEEADMAYTAFLLQTNNMAAKVQEDPEKV   764
human_P01833           EEFVAT-----TESTTETKEPKKAKRSSKEEAEMAYKDFLLQSSTVAAEAQDGPQEA   764
mouse_O70570           DEIVTT-----TECTAEPEESKKAKRSSKEEADMAYSAFLLQSSTIAAQVHDGPQEA   771
dog_A0A8I3MFY4         DECSAATT--TTEKTMESEEPKKAKRSSKEEADMAYTAFLLQTNNMAADVQEGHGEA   762
                       :*  ::     **   * :* ***********:***. ****:..:**..::.  :.
```

**Supplemental Figure S6. Alignment of ferret J chain and pIgR with human, mouse, and dog**. (**A**) Ferret J chain and (**B**) polymeric immunoglobulin receptor (pIgR) were aligned to homologous amino acid sequences from human, mouse, and dog using Clustal Omega[57]. The accessions for each sequence are indicated at the left of each alignment. pIgR signal, transmembrane, and cytoplasmic domains were determined using the ferret pIgR sequence with SignalP 6.0 and Phobius[60,61]. Secretory component domains D1-D5 were inferred from the human domain annotations in Uniprot.

### Supplemental Tables

**Supplemental Table S1.** Generation of BCR amplicons from ferret tissues for NGS and tissue-specific lineage diversity analysis.

| Ferret | Cell Type | # Cells ($\times 10^6$) | Viability (%) | RNA (ng) | VH PCR Sequenced (ng) | | | Total Lineages | C3 Clones | # Single-Tissue Clones | % Single-Tissue Clones | Order | | | | | |
|---|---|---|---|---|---|---|---|---|---|---|---|---|---|---|---|---|---|
| | | | | | **IgA/G/M** | | | | | | | **0** | **1** | **2** | **3** | **4** | **5** |
| Steady-State Dam | NT | 2.05 | 80.39 | 238.5 | 1355 | | | 971 | 614 | 275 | 44.79 | 514 | 26.2 | 9.0 | 7.2 | 6.5 | 6.2 |
| | BAL | 1.05 | 95.45 | 148.5 | 1877.5 | | | 365 | 210 | 143 | 68.1 | 197 | 25.3 | 11.9 | 8.7 | 7.4 | 6.8 |
| | Lung | 7.85 | 89.71 | 2808 | 1657.5 | | | 3348 | 1105 | 936 | 84.71 | 886 | 161.6 | 58.4 | 40.3 | 33.7 | 30.2 |
| | LN | 0.85 | 77.27 | 232.5 | 1637.5 | | | 34710 | 2822 | 1384 | 49.04 | 1409 | 512.7 | 85.4 | 32.0 | 21.9 | 18.1 |
| | PBMC | 2.95 | 95.16 | 487.5 | 547.5 | | | 42755 | 4851 | 913 | 55.5 | 2083 | 859.9 | 145.3 | 58.9 | 39.7 | 32.0 |
| | Intestine | 2 | 93.02 | 453 | 560 | | | 3553 | 1641 | 1015 | 61.85 | 1296 | 252.0 | 29.2 | 13.5 | 10.1 | 8.8 |
| | Spleen | 1.08 | 89.58 | 385.5 | 1870 | | | 4498 | 3779 | 1645 | 77.9 | 1186 | 503.5 | 226.9 | 132.5 | 93.8 | 74.8 |
| Infected Male | Oral | ND | ND | 238.5 | 782.6 | 474.6 | 432.6 | 12199 | 10195 | 3010 | 29.52 | 8116 | 725.8 | 22.3 | 10.5 | 8.1 | 7.1 |
| | Nasal | ND | ND | 118.5 | 415.8 | 431.2 | 597.8 | 10353 | 8873 | 1312 | 14.79 | 6837 | 607.4 | 19.9 | 9.6 | 7.5 | 6.6 |
| | NT | 20.5 | 88.17 | 2925 | 954.1 | 2000 | 2000 | 19000 | 10193 | 2360 | 23.15 | 3507 | 87.5 | 7.8 | 4.8 | 4.0 | 3.7 |
| | Tonsil | 1 | 95.24 | 279 | 2000 | 2000 | 2000 | 88276 | 41559 | 28537 | 68.67 | 16941 | 256.2 | 10.9 | 6.1 | 5.0 | 4.5 |
| | BAL | 2 | 97.56 | 619.5 | 2000 | 2000 | 2000 | 16575 | 11573 | 2155 | 18.62 | 5034 | 79.6 | 6.0 | 3.8 | 3.3 | 3.1 |
| | Lung | 8.9 | 94.18 | 13364 | 2000 | 2000 | 2000 | 13471 | 7903 | 1348 | 17.06 | 5582 | 142.1 | 6.9 | 4.3 | 3.6 | 3.4 |
| | LN | 5.7 | 96.61 | 6393 | 1142.6 | 2000 | 2000 | 166925 | 20997 | 9650 | 45.96 | 9080 | 771.3 | 33.8 | 15.0 | 11.2 | 9.6 |
| | PBMC | 3.55 | 90.91 | 834 | 2000 | 2000 | 2000 | 121304 | 26778 | 17160 | 64.08 | 8392 | 235.9 | 14.3 | 7.5 | 6.0 | 5.4 |
| | Spleen | 13 | 88.14 | 8775 | 2000 | 2000 | 2000 | 169689 | 24505 | 9717 | 39.65 | 11042 | 710.2 | 31.6 | 14.4 | 10.8 | 9.3 |

NT: nasal turbinates; BAL: bronchoalveolar lavage; LN: lymph node; PBMC: peripheral blood mononuclear cells; ND: not determined

**Supplemental Table S2.** IgG and IgA isolation from ferret biofluids, mass spectrometry quantification, and proteomic lineage diversity analysis.

| Ferret | Biofluid | Time Point | Isotype | Volume (ml) | IgG (mg) | IgA (mg) | Total Lineages | Total XIC | Shannon Entropy ($H$) | Effective Shannon ($e^H$) | Simpson Diversity ($D$) | Simpson - 1 Diversity ($1-D$) | Effective Simpson ($1/D$) |
|---|---|---|---|---|---|---|---|---|---|---|---|---|---|
| Steady-State Dam | Serum | 12 WPP | HA-Specific IgG | 1 | ND | NA | 32 | 4.47E+07 | 1.05 | 2.86 | 0.66 | 0.34 | 1.52 |
| | | | IgG | | 1 | NA | 165 | 2.33E+09 | 3.85 | 46.86 | 0.05 | 0.95 | 21.78 |
| | | | IgA | | NA | 0.3 | 81 | 9.21E+08 | 3.29 | 26.78 | 0.07 | 0.93 | 13.85 |
| | Milk | 8 WPP | IgG | 0.06 | 0.2 | NA | 47 | 2.53E+08 | 2.85 | 17.37 | 0.12 | 0.88 | 8.07 |
| | | | IgA | | NA | 0.1 | 8 | 3.15E+06 | 1.79 | 5.96 | 0.19 | 0.81 | 5.17 |
| | URT | 12 WPP | IgA | 0.7 | NA | <0.005 | 7 | 1.05E+07 | 1.35 | 3.87 | 0.29 | 0.71 | 3.51 |
| Kit | Serum | 8 WPP | IgG | 0.15 | 0.028 | NA | 62 | 4.58E+08 | 2.23 | 9.28 | 0.21 | 0.79 | 4.78 |
| | | | IgA | | NA | 0.015 | ND | ND | ND | ND | ND | ND | ND |
| Infected Male | Serum | 0 DPI | IgG | 0.09 | 0.11 | NA | 153 | 3.45E+09 | 3.11 | 22.39 | 0.12 | 0.88 | 8.15 |
| | | | IgA | | NA | 0.022 | 115 | 1.13E+09 | 2.57 | 13.07 | 0.19 | 0.81 | 5.26 |
| | | 7 DPI | IgG | 0.13 | 0.233 | NA | 84 | 1.38E+09 | 2.91 | 18.32 | 0.09 | 0.91 | 10.77 |
| | | | IgA | | NA | 0.017 | 126 | 9.52E+08 | 3.24 | 25.45 | 0.11 | 0.89 | 9.41 |
| | | 14 DPI | IgG | 0.4 | 1.37 | NA | 156 | 2.51E+08 | 3.29 | 26.77 | 0.09 | 0.91 | 10.72 |
| | | | IgA | | NA | 0.02 | 50 | 3.32E+08 | 2.85 | 17.29 | 0.09 | 0.91 | 11.23 |
| | | 28 DPI | HA-Specific IgG | 0.26 | 0.362 | NA | 112 | 4.87E+08 | 1.88 | 6.56 | 0.45 | 0.55 | 2.23 |
| | | | IgG | | | NA | 67 | 5.87E+08 | 2.97 | 19.41 | 0.1 | 0.9 | 10.05 |
| | | | IgA | | NA | 0.33 | 39 | 1.50E+08 | 2.74 | 15.48 | 0.1 | 0.9 | 10.51 |
| | BAL | 7 DPI | IgG | 0.02 | <0.005 | NA | 9 | 2.21E+07 | 2.01 | 7.49 | 0.16 | 0.84 | 6.41 |
| | | 28 DPI | IgG | 0.85 | <0.005 | NA | 139 | 5.61E+08 | 3.13 | 22.84 | 0.11 | 0.89 | 9.17 |

WPP: weeks post-prime; DPI: days post-infection; NA: not applicable; ND: not determined; URT: upper respiratory tract; BAL: bronchoalveolar lavage; XIC: extracted ion chromatogram; HA: hemagglutinin

**Supplemental Table S3.** Percent identity matrices comparing the amino acid sequences of ferret IgG subclasses with those of mouse, human, and dog.

| ***Mustela putorius furo* (ferret)** | | ***Mus musculus* (mouse)** | | | | ***Homo sapiens* (human)** | | | | ***Canis familiaris* (dog)** | | | | |
|---|---|---|---|---|---|---|---|---|---|---|---|---|---|---|
| Subclass | Region | IgG1 | IgG2a | IgG2b | IgG3 | IgG1 | IgG2 | IgG3 | IgG4 | IgG1 | IgG2*01 | IgG2*02 | IgG3 | IgG4 |
| IgG2 | whole | 61.95 | 62.35 | 61.11 | 63.89 | 69.3 | 67.92 | 68.11 | 68.03 | 77.81 | 80.92 | 80.62 | 76.78 | 77.19 |
| IgG2 | CH1 | 71.58 | 73.68 | 71.58 | 70.53 | 73.96 | 71.88 | 72.92 | 72.92 | 91.67 | 92.71 | 92.71 | 89.58 | 91.67 |
| IgG2 | Hinge | 25 | 27.78 | 27.78 | 16.67 | 33.33 | 25 | 37.5 | 33.33 | 18.18 | 31.25 | 31.25 | 28.57 | 18.18 |
| IgG2 | CH2 | 66.36 | 68.22 | 68.22 | 73.83 | 72.9 | 72.64 | 73.83 | 73.83 | 78.5 | 81.31 | 81.31 | 72.9 | 78.5 |
| IgG2 | CH3 | 52.88 | 51.92 | 50 | 55.77 | 64.42 | 64.42 | 62.5 | 61.54 | 70.75 | 77.36 | 76.42 | 75.47 | 68.87 |
| IgG4 | whole | 61.83 | 62.54 | 60.06 | 64.09 | 67.19 | 65.52 | 66.15 | 65.62 | 75.16 | 79.01 | 78.7 | 75 | 74.53 |
| IgG4 | CH1 | 71.58 | 73.68 | 71.58 | 70.53 | 73.96 | 71.88 | 72.92 | 72.92 | 91.67 | 92.71 | 92.71 | 89.58 | 91.67 |
| IgG4 | Hinge | 22.22 | 33.33 | 20 | 26.67 | 37.5 | 27.27 | 46.15 | 36.36 | 0 | 23.08 | 23.08 | 15.38 | 0 |
| IgG4 | CH2 | 65.14 | 66.97 | 65.14 | 71.56 | 66.06 | 64.81 | 66.06 | 66.06 | 72.48 | 75.23 | 75.23 | 68.81 | 72.48 |
| IgG4 | CH3 | 52.88 | 51.92 | 50 | 55.77 | 64.42 | 64.42 | 62.5 | 61.54 | 70.75 | 77.36 | 76.42 | 75.47 | 68.87 |

**Supplemental Table S4.** Structure prediction and alignment of ferret IgG against human IgG1.

| | | **Sequence Alignment Score** | | | | | | **RMSD (Å)** | | | | | |
|---|---|---|---|---|---|---|---|---|---|---|---|---|---|
| Species/Subclass | | Ferret IgG2 | | | Ferret IgG4 | | | Ferret IgG2 | | | Ferret IgG4 | | |
| | Constant Region | CH1 | CH2 | CH3 | CH1 | CH2 | CH3 | CH1 | CH2 | CH3 | CH1 | CH2 | CH3 |
| Human | CH1 | 364 | | | 364 | | | 0.513 | | | 0.605 | | |
| | CH2 | | 444.8 | | | 410.6 | | | 0.607 | | | 0.662 | |
| | CH3 | | | 419.9 | | | 398.3 | | | 0.465 | | | 0.463 |
| Ferret IgG2 | CH1 | | | | 498.5 | | | | | | 0.335 | | |
| | CH2 | | | | | 480.7 | | | | | | 0.639 | |
| | CH3 | | | | | | 548.7 | | | | | | 0.226 |

RMSD: Root mean square deviation

**Supplemental Table S5.** Primers used to amplify ferret IGHV transcripts.

| Primer Name_Direction | Sequence (5' --> 3') |
| --- | --- |
| F_HV.I_fwd | CAGGTCCATCTGTTACAGTCTGG |
| F_HV.III.1_fwd | GRTGCAGYTGGTGGARTCTGGGG |
| F_HV.III.2_fwd | GAGGTGSAGCTGGTGGAGRCTGG |
| F_HV.III.3_fwd | GAKGTGMAGCTKGTGGAATCTGG |
| F_HV.III.4_fwd | GGTGCAGCTGGTGGAGTCTGGGG |
| F_HV.IV_fwd | CAACTTACACTTCAGGAGTCAGG |
| F_HV.VII_fwd | CAGGTGCAGYTGGTGCARTCWGA |
| Mpf C.H1a_rev | GCTGCAGAGGCTCAGTGGGAAGACACT |
| F_IgG_rev | GTGGGAAAACCGATGGGGCC |
| F_IgM_rev | CAGGTGATGAGGGGGAAGAG |
| Fe-IGHJ* | CTGAGGAGACGGTGACC |

*Primer sequence from Wong et al., 2020

**Supplemental Table S6.** Comparison of proteases used to digest ferret IgG for mass spectrometry. Trypsin was used to digest immunoglobulins from the steady-state dam and Alpha-lytic protease was used to digest immunoglobulins from the infected male ferret.

| Protease | Total XIC | CDRH3 XIC | Average Peptide Length | Total Lineages | Total Informative CDRH3 peptides |
| --- | --- | --- | --- | --- | --- |
| Trypsin (Tryp) | 2.82E+10 | 2.49E+08 | 17.47 | 78 | 195 |
| Alpha-lytic Protease (aLP) | 6.41E+09 | 4.13E+08 | 15.21 | 217 | 376 |

XIC: extracted ion chromatogram
